# CD8 is constitutively enriched on T cell microvilli, facilitating adhesion and trimeric cooperativity during T cell activation

**DOI:** 10.64898/2026.12.07.771762

**Authors:** Elianna Lai, Suzi Kim, Hamidreza Akhbariyoon, Aniket Naik, Aleksandra Klimas, Michael J. Calderon, Ronnie Zhang, Simon C. Watkins, Jonathan E. Henninger, Yongxin Zhao, En Cai

## Abstract

T cell microvilli are dynamic membrane protrusions that scan antigen-presenting surfaces and mediate T cell activation, yet how the coreceptor CD8 is organized on these protrusions to cooperate with the T cell receptor (TCR) in antigen sensing and signal initiation remains unclear. Using expansion microscopy, we show that CD8 is preferentially enriched on microvilli relative to TCR in resting effector T cells and is retained following activation as TCR is depleted. Live-cell imaging on supported lipid bilayers reveals that without cognate antigen, CD8 binds pMHC-I to promote weak, transient adhesion, supporting sustained surface interaction for antigen surveillance. During activation, CD8 co-engagement with TCR is required to sustain microvillar close contacts and drive full signaling. These findings point to constitutive microvillar CD8 enrichment as a priming mechanism supporting antigen sensing, cooperative CD8–TCR–pMHC-I engagement, and productive TCR signaling, particularly when antigen is scarce, offering a conceptual framework to tune antigen sensitivity in T cell-based immunotherapies.

## Introduction

T cells continuously survey antigen-presenting cell (APC) surfaces for peptide-major histocompatibility complex (pMHC) recognized by their T cell receptors (TCRs). Engagement of cognate pMHC initiates signaling pathways that drive T cell activation and effector function (*1*). This antigen recognition process combines remarkable sensitivity with fine specificity: T cells can distinguish peptides differing by a single amino acid while detecting rare agonist pMHCs among a vast excess of non-stimulatory self-pMHCs (*2–4*). In highly sensitive experimental systems, a single agonist pMHC can initiate calcium signaling, and only a few complexes are sufficient to trigger cytotoxicity (*5*, *6*). How T cells achieve this combination of sensitivity and discrimination during their initial encounter with an APC remains incompletely understood.

Coreceptor engagement and kinetic proofreading provide complementary explanations for these capabilities. CD8 and CD4 bind MHC class I and class II, respectively, and facilitate proximal TCR signaling through the Src-family kinase Lck. Their contribution to antigen sensitivity can be substantial: blocking CD4 increased the ligand-detection threshold from a single agonist pMHC to approximately 30 ligands, whereas disrupting CD8–MHC-I binding markedly reduced cytotoxic T-cell sensitivity (*5*, *6*). Kinetic proofreading models address ligand discrimination by proposing that productive signaling requires progression through a series of biochemical steps before ligand dissociation reverses that progress (*7*). This process introduces a built-in time delay, such that only sufficiently sustained receptor engagement can accumulate enough signal to trigger a productive response (*7*). While these mechanisms explain how receptor engagement is translated into intracellular signaling, how nanoscale membrane organization and contact dynamics shape the initial encounters on which signaling depends remains an open question.

T cell microvilli provide a physical framework for antigen surveillance. These dynamic, actin-rich protrusions repeatedly palpate opposing surfaces, enabling rapid exploration at the T cell–APC interface. Live-cell imaging has shown that microvilli survey approximately 98% of the opposing surface within 1 min, with individual contacts persisting for roughly 3.5–6 s (*8*). This contact duration may provide a temporal window for ligand discrimination, allowing short-lived, non-stimulatory TCR–pMHC interactions to dissociate, while agonist engagement promotes microvillar contact stabilization. Together, these behaviors couple rapid surface scanning with sustained membrane contact at sites of antigen recognition.

Microvilli also organize the molecular machinery involved in adhesion and signaling. Imaging studies have reported enrichment of TCR, CD4, CD2, Lck, and LAT on microvilli (*9–12*), suggesting that these protrusions act as pre-assembled sensory hubs. However, live-cell imaging of effector CD8+ T cells revealed that TCR patches move dynamically between microvillar and non-microvillar regions, indicating that their association with microvilli is not obligatory (*13*). Microvillar contact geometry provides an additional layer of regulation: in a reconstituted glycocalyx system, CD2 stabilized small, close contacts (*10*) that excluded the bulky phosphatase CD45 and supported antigen-dependent signaling, consistent with the kinetic segregation model of TCR triggering (*14*, *15*). Cognate antigen recognition selectively stabilizes individual microvillar contacts, prolonging dwell time and promoting immunological synapse formation (*8*). Thus, microvilli link physical surface exploration to local membrane environments favorable for receptor engagement and signal transduction.

Despite these advances, the spatial organization of CD8 relative to microvilli during antigen surveillance has remained poorly defined. CD8 binds the membrane-proximal α3 domain of MHC-I and forms a trimolecular complex with TCR and pMHC-I. This cooperative interaction reinforces receptor engagement and positions CD8-associated Lck near the TCR–CD3 complex, promoting phosphorylation of immunoreceptor tyrosine-based activation motifs (ITAMs) and downstream signaling (*16–19*). CD8 contributes particularly strongly to recognition of low-affinity pMHC ligands, whereas higher-affinity TCR–pMHC interactions can support activation with reduced dependence on CD8 engagement (*17*, *20*). In some systems, this dependence is pronounced: abolishing CD8–MHC-I binding prevented CTL activation across all peptide concentrations tested (*6*). Furthermore, micropipette adhesion-frequency measurements revealed a two-stage cooperative binding process in which initial TCR engagement of agonist pMHC-I initiates proximal signaling that enables Src-family-kinase-dependent CD8 co-engagement of the same pMHC-I molecule (*16*). This cooperation produces a synergistic increase in adhesion after an approximately 1-s delay, preferentially enhancing binding to more potent ligands and thereby amplifying antigen discrimination (*16*). While these findings establish how CD8 cooperates with an already engaged TCR, they leave open its role prior to cognate recognition: how is CD8 positioned during the initial search for antigen, and does it contribute to microvillar surveillance and contact stabilization before, or independently of, cognate TCR engagement?

Here, we combined expansion microscopy–based Nanoscale Membrane Architecture Profiling (NanoMAP) (*9*) with live-cell TIRF-based synaptic contact mapping (TIRF-SCM) (*8*) to resolve the spatial organization and dynamics of CD8 during microvillar antigen surveillance. Across resting, bead-activated, and tumor-conjugated effector CD8⁺ T cells, we find that CD8 is constitutively enriched on microvilli independently of TCR and is retained on microvilli during and after activation even as TCR is selectively depleted. Live-cell TIRF-SCM imaging of T cell activation on supported lipid bilayers further reveals that as microvilli form initial contacts with the bilayer, CD8 either already occupies or rapidly populates these nascent sites, consistently outnumbering TCR-occupied contacts during early activation. Moreover, in the absence of cognate antigen, CD8 interacts with pMHC-I to promote weak, transient cell adhesion, prolonging surface interaction for T cell antigen surveillance. During activation, CD8 co-engagement is required to sustain microvillar close contacts, as TCR engagement alone generates only partial contacts insufficient to support full signaling. Together, these dynamic observations suggest that CD8 primes nascent microvillar contacts for cooperative TCR–pMHC-I co-engagement and close-contact formation. Integrating these structural and dynamic findings, we propose extending the classical two-stage model (*16*) with an upstream priming stage (Stage 0), in which constitutive CD8 microvillar enrichment enables weak, TCR-independent CD8–pMHC-I tethering that prepares contact sites for efficient antigen recognition, cooperative membrane apposition, and full T cell activation. Furthermore, CD8 becomes increasingly critical for productive TCR signaling when cognate pMHC-I is scarce, a common barrier to effective T cell recognition of cancer cells. Targeting CD8’s microvillar organization or TCR-independent adhesion kinetics may therefore offer new strategies for tuning T cell antigen sensitivity in immunotherapeutic design.

## Results

### Super-resolution imaging reveals CD8 is preferentially enriched on microvilli

To characterize nanoscale receptor distribution relative to T cell surface topology, we used our recently developed super-resolution imaging and quantitative analysis platform, Nanoscale Membrane Architecture Profiling (NanoMAP) (*9*). NanoMAP integrates expansion microscopy (ExM) (*21–23*), which isotropically expands specimens to achieve an effective lateral resolution of ∼60 nm (**fig. S1, A to D**). T cells were labeled with wheat germ agglutinin (WGA) to delineate the plasma membrane and with fluorescent antibodies against receptors of interest, enabling 3D profiling of receptor spatial organization relative to microvilli (**Fig. 1; fig. S1, E and F**).

**Fig. 1.**
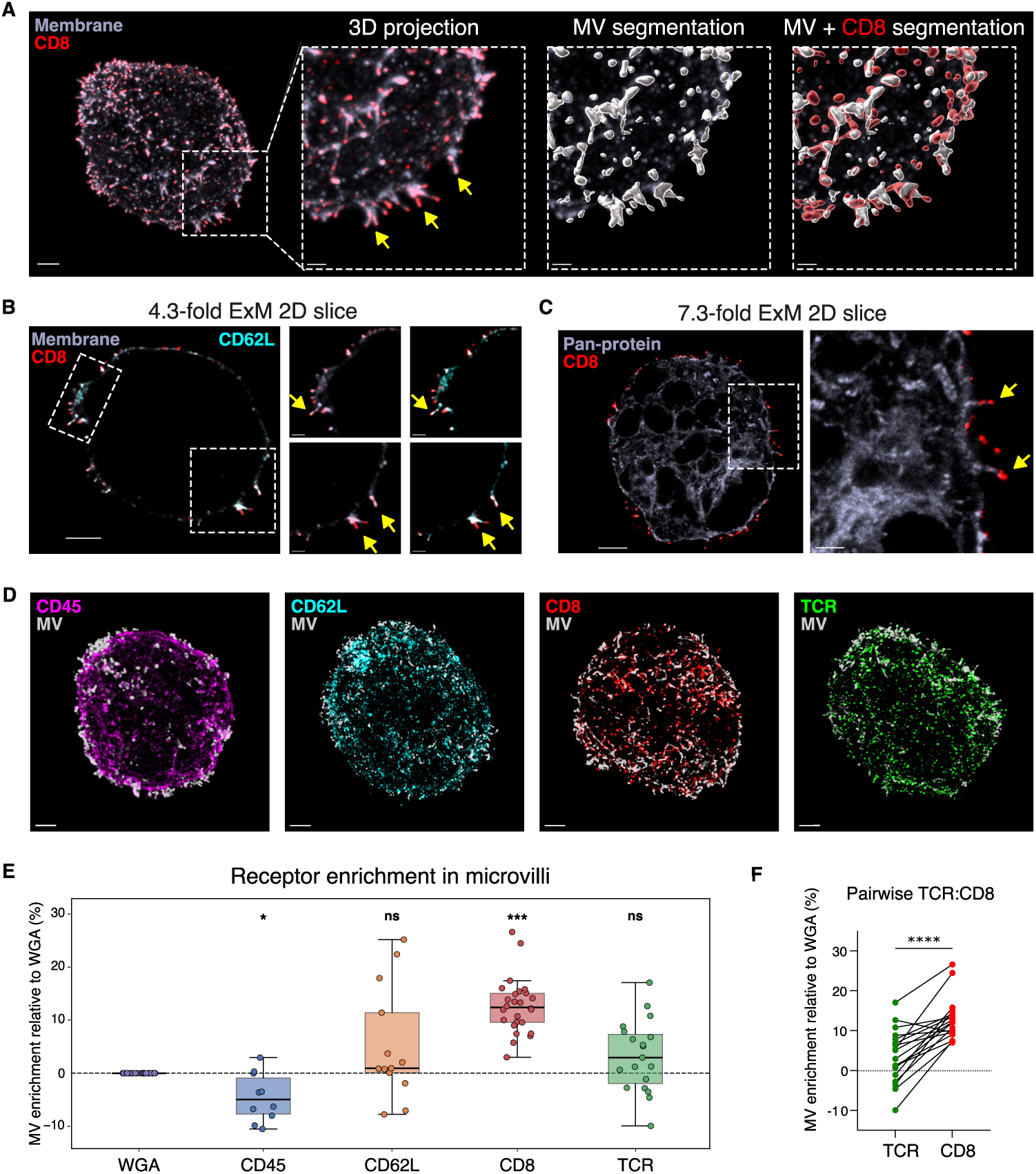
CD8 is preferentially enriched on microvilli. **(A)** ExM image of an OT-I T cell stained for CD8 (red) and with WGA (purple). Insets show CD8 at microvillar tips (yellow arrows), microvillus segmentation, and their overlap. **(B)** 2D slice of the cell in (A) co-stained for CD62L (cyan), showing CD8 co-enrichment with CD62L and WGA (yellow arrows). **(C)** Fully expanded (7.3×) 2D ExM image of an OT-I T cell stained for CD8 (red) and with NHS-ester pan-protein label (blue); inset shows CD8 nanoclusters in microvilli (yellow arrows). **(D)** 3D ExM images of OT-I T cells stained for CD45 (magenta), CD62L (cyan), CD8 (red), or TCR (green) with WGA-labeled microvilli (gray). **(E)** Microvillar enrichment of each receptor normalized to WGA fluorescence: CD45 (*n* = 10 cells pooled from three mice), CD62L (*n* = 13 cells from four), CD8 (*n* = 26 cells from five), and TCR (*n* = 19 cells from four). Box plots show median, interquartile range (IQR), and 1.5× IQR whiskers, with individual cells overlaid; dashed line, no enrichment (y = 0). Welch’s *t* test with Bonferroni correction versus WGA. **(F)** Paired comparison of TCR and CD8 microvillar enrichment in the same cells (*n* = 18 cells pooled from three mice); two-tailed Wilcoxon signed-rank test. Scale bars, 2 µm [(A) to (D)] and 0.5 µm (insets). \**P* < 0.05, \*\*\**P* < 0.001; n.s., not significant.

As a benchmark, we applied NanoMAP to effector CD8^+^ T cells from C57BL/6 mice and resolved characteristic microvillar dimensions: lengths of 0.1-0.5 µm, a median width of 0.12 µm, and a mean of ∼300 microvilli per cell (**fig. S1, G and H**), which closely match previous scanning electron microscopy (SEM) measurements (*11*, *24*, *25*). We also mapped TCR nanoclusters on effector OT-I T cells, finding volumes predominantly between 0.001 and 0.022 µm^3^ (**fig. S1, I and J**), consistent with prior STORM and PALM measurements (*26*). These benchmarks confirm that NanoMAP can resolve 3D T cell surface topology alongside nanoscale receptor organization.

Next, we profiled CD8 distribution on resting effector OT-I T cells. Unlike the continuous WGA membrane signal, CD8 exhibited a punctate distribution, forming nanoclusters prior to antigen engagement that preferentially localized to microvilli (**Fig. 1A and B; movie S1**). Structured illumination microscopy (SIM; ∼100 nm resolution) confirmed this microvillar enrichment, ruling out ExM-specific artifacts (**fig. S3A**). At higher expansion (∼7.3×; ∼35 nm resolution) using fluorescent NHS-ester pan-protein labeling, CD8 nanoclusters remained enriched on microvilli, particularly near their tips (**Fig. 1C**, yellow arrows). Prior studies have shown that CD4, CD2, Lck and LAT are enriched on microvilli prior to TCR activation (*10*, *12*, *27*); our data demonstrate that CD8 is similarly pre-enriched, supporting the view that microvilli act as pre-assembled signaling hubs. Notably, CD8 displayed an even stronger preference for microvilli than the canonical microvillar marker CD62L (**Fig. 1B and D**), indicating receptor-specific spatial sorting on microvilli.

To quantify this receptor-specific spatial organization on microvilli (MV), we compared CD8, CD62L, and TCR using both volumetric occupancy and membrane-normalized fluorescence intensity in the MV region (**Fig. 1, D and E; fig. S2**). By volume, CD8 nanoclusters showed the highest microvillar occupancy (65%), exceeding that of CD62L (53%) and TCR (46%) (**fig. S2, A and B**). We next assessed the proportion of receptor fluorescence signals distributed within MV regions. Because membrane folding on microvilli naturally concentrates membrane-associated signals relative to the flatter cell body, we normalized regional receptor fluorescence intensity to the corresponding WGA signal (**fig. S2, C to G**), yielding a relative global enrichment metric in which values >0 indicate enrichment and values <0 indicate exclusion. Among all tested receptors, CD8 exhibited the highest global microvillar enrichment (**Fig. 1E**). By contrast, TCR showed only a modest, non-significant enrichment, indicating that it resides on both microvilli and the cell body, consistent with previous lattice light-sheet microscopy (LLSM) observations (*13*). Conversely, the phosphatase CD45 was excluded from microvilli (**Fig. 1E**), consistent with its reported pre-exclusion from microvillar tips (*28*). Paired measurements in co-stained cells confirmed that CD8 microvillar enrichment was significantly greater than that of TCR (**Fig. 1F**). This preferential enrichment was conserved across mouse strains and species, appearing in both polyclonal wild-type C57BL/6 and primary human peripheral blood mononuclear cell (PBMC)–derived CD8⁺ T cells by both volumetric and intensity metrics (**fig. S3, B to G**). Together, these findings establish that CD8 is preferentially enriched on microvilli relative to TCR and CD62L on effector CD8⁺ T cells prior to antigen encounter.

### CD8 and TCR form partially distinct nanocluster pools on the cell surface

Next, we examined the spatial relationship between CD8 and TCR on the T cell surface. Consistent with prior reports, TCR also formed nanoclusters prior to antigen engagement (**Fig. 2, A to C; fig. S4A**) (*11*, *12*, *29*). Across the entire plasma membrane, CD8 and TCR nanoclusters showed only partial colocalization (∼50%; **fig. S4B**). Although TCR and CD8 nanoclusters exhibited comparable median volumes (**fig. S4C**), TCR clusters had a higher surface density (3.3 vs. 2.5 clusters/µm²; **fig. S4D**), indicating that TCR is more broadly distributed across the cell surface. On microvilli, however, CD8 accounted for significantly larger fractions of total cluster number (47% vs. 35%), total fluorescence intensity (72% vs. 56%), and total cluster volume (69% vs. 53%) than TCR (**fig. S4, E to H**). Together, these findings indicate that CD8 and TCR reside in partially distinct spatial pools on the resting T cell surface. This spatial segregation mirrors PALM and dSTORM observations that CD4 and TCR occupy separate membrane islands (*30*), supporting a model in which coreceptors are not pre-clustered with TCR at rest but are recruited upon antigen engagement.

**Fig. 2.**
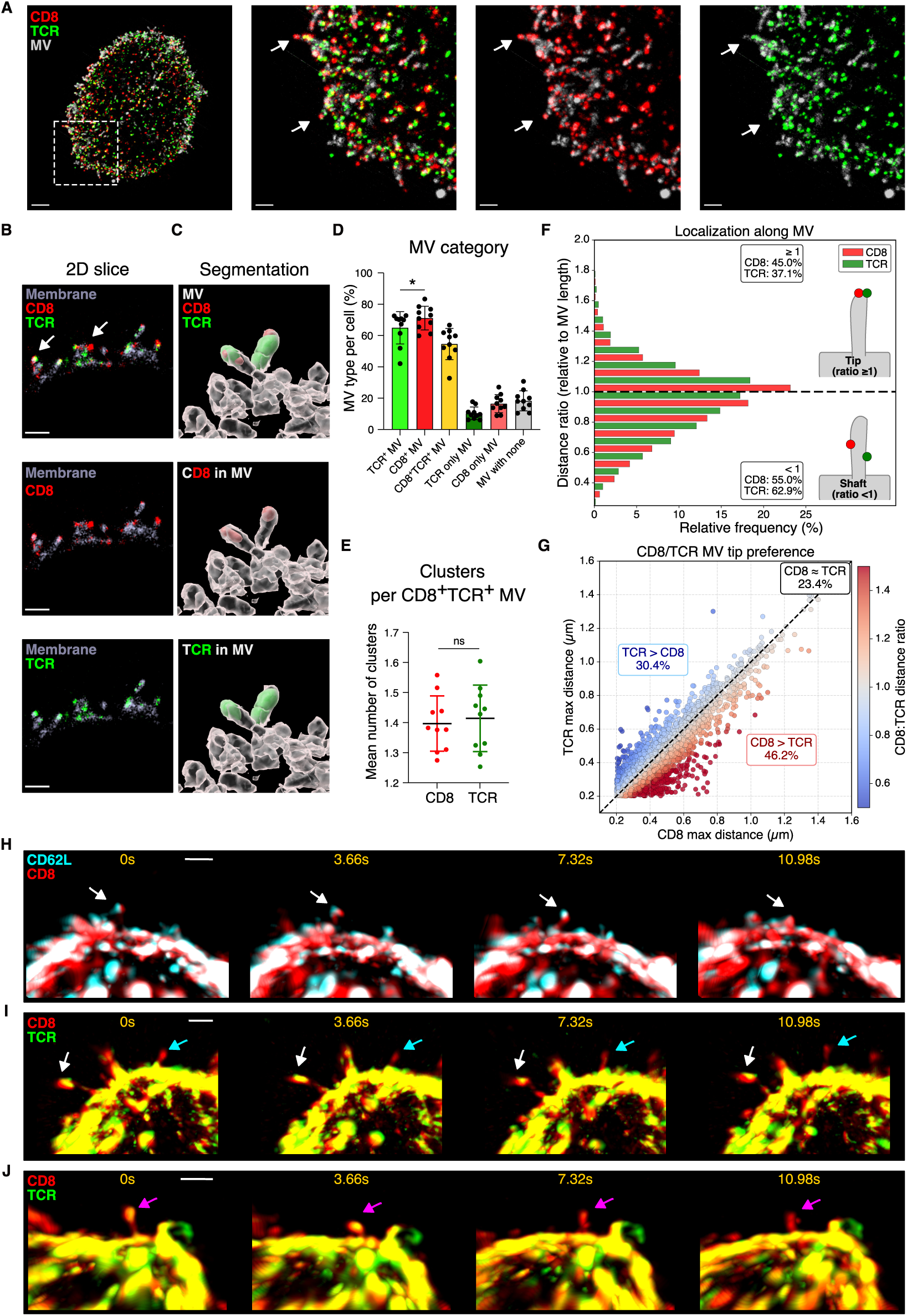
CD8 and TCR co-occupy microvilli, but only CD8 consistently moves with them. **(A to C)** ExM images of an OT-I T cell stained for CD8 (red) and TCR (green) with segmented WGA-labeled microvilli (gray). **(A)** 3D view. **(B)** 2D slice of the cell in (A). **(C)** Two segmented microvilli containing both receptors. White arrows, CD8 and TCR clusters on microvilli. Scale bars, 2 µm (A) and 0.5 µm [insets and (B)]. **(D)** Microvilli categorized by receptor content; two-tailed Wilcoxon signed-rank test (TCR⁺ vs. CD8⁺). **(E)** Number of TCR and CD8 clusters per CD8⁺TCR⁺ microvillus, per cell; paired *t* test on per-cell means. **(F)** Distribution of cluster distance ratios (distance from microvillar base ÷ microvillar length) for all microvillar TCR and CD8 clusters; ratios ≥1 indicate tip localization. **(G)** Position of the most distal TCR and CD8 cluster in each CD8⁺TCR⁺ microvillus, colored by CD8:TCR distance ratio (red, CD8 higher; white, equal; blue, TCR higher); dashed line, y = x. **(D to G)** *n* = 10 cells pooled from three mice; bars show mean ± SD. **(H to J)** Lattice SIM time-lapse images (3.66-s intervals) of live OT-I T cells. **(H)** CD8 (red) co-moving with CD62L⁺ (cyan) microvilli (white arrows). **(I and J)** CD8 (red) and TCR (green). **(I)** TCR co-moving with CD8⁺ microvilli (white arrows) and CD8⁺ microvilli consistently lacking TCR (cyan arrows). **(J)** TCR transiently associating with microvilli (magenta arrows). Scale bars, 1 µm. \**P* < 0.05; n.s., not significant.

Because microvilli are thought to serve as sensory hubs pre-enriched with signaling machinery, we next quantified microvillar occupancy by CD8 and TCR nanoclusters. Most microvilli contained both CD8 and TCR (55%), whereas smaller fractions contained only CD8 (17%), only TCR (10%), or neither receptor (18%) (**Fig. 2D**). Double-positive (CD8⁺TCR⁺) microvilli contained an average of 1.4 clusters of each receptor (**Fig. 2E**). Notably, about 65% of microvilli contained TCR clusters—higher than the 40–50% TCR⁺ microvilli previously reported using LLSM and TIRF (*8*), likely reflecting the higher 3D spatial resolution of NanoMAP.

We next asked whether CD8 exhibits a stronger preference for microvillar tips than TCR. To assess intra-microvillar localization, we normalized each cluster’s distance from the cell body to the height of its host microvillus, defining a distance ratio in which values ≥1 denote tip localization and values <1 denote shaft localization (**Fig. 2F**). Because WGA membrane fluorescence tapers toward the microvillar tip, the distal extremity is not always captured during microvillus segmentation, slightly underestimating true microvillar length; in contrast, bright receptor clusters enriched at the tip are readily segmented, yielding distance ratios >1 (and occasionally up to ∼1.8 when large clusters reside on very short microvilli). Both receptors were distributed along the length of microvilli, with CD8 showing a slightly higher fraction at tips (45%) than TCR (37%) on resting cells (**Fig. 2F**). Comparing the most distal cluster of each receptor on individual CD8⁺TCR⁺ microvilli revealed that CD8 occupied a more distal position in 46.2% of microvilli, compared with 30.4% for TCR, and 23.4% showing equal positioning (**Fig. 2G**). Collectively, these results demonstrate that CD8 and TCR frequently co-occupy microvilli on resting T cells, with CD8 exhibiting a modest positional bias toward the microvillar tip.

### CD8 moves consistently with microvilli during antigen surveillance

Microvilli are highly dynamic during antigen surveillance, and TCR clusters have been reported to associate transiently with microvilli and translocate between protrusions on resting T cells (*13*). To determine how CD8 moves relative to microvilli and TCR clusters during active surveillance, we performed live-cell 3D lattice structured illumination microscopy (SIM) of effector OT-I T cells interacting with unpulsed bone marrow–derived dendritic cells (BMDCs), acquiring z-stacks at 3.66-s intervals with ∼150 nm lateral resolution (**movies S2 and S3**). Using CD62L as a microvillar marker, we examined CD8 dynamics and found that CD8 clusters stably colocalized with CD62L⁺ microvilli, moving with them throughout protrusion extension and retraction (**Fig. 2H**, white arrows). When comparing CD8 and TCR within the same cell, TCR clusters displayed three distinct behaviors relative to CD8⁺ microvilli: synchronous co-movement (**Fig. 2I**, white arrows), persistent spatial exclusion (**Fig. 2I**, cyan arrows), and transient, reversible association (**Fig. 2J**, magenta arrows).

Together, these observations demonstrate that CD8 and TCR clusters exhibit divergent dynamics during antigen surveillance: whereas TCR associates with microvilli only transiently (*13*), CD8 maintains persistent microvillar association. This kinetic separation indicates that CD8 and TCR occupy independent membrane domains with distinct dynamic behaviors on the T cell surface.

### Activation depletes TCR from microvilli while largely retaining CD8

We next examined how T cell activation reshapes the surface distribution of TCR and CD8. Following T cell activation, TCRs are removed from the cell surface through internalization and physical release of TCR-containing membrane (*31–35*). To profile CD8 and TCR distributions post-activation, we stimulated effector OT-I T cells with magnetic beads coated with agonist N4 pMHC monomers for 10 min, 30 min, 1 h, and 2 h (**fig. S5**). Whole-cell TCR cluster intensity density significantly declined by 1 h and remained depressed at 2 h (**Fig. 3, A and B; fig. S6A**), consistent with flow cytometry measurements showing reduced surface TCR levels at these time points (**fig. S6B**). This post-activation decrease was accompanied by a reduction in TCR cluster volume (**fig. S6C**). In contrast, whole-cell CD8 cluster intensity density remained unchanged at 1 h and 2 h relative to resting cells (**Fig. 3, A and B**). A modest transient increase at 10 and 30 min likely reflects the recruitment of dispersed, sub-threshold CD8 molecules into detectable nanoclusters during early activation.

**Fig. 3.**
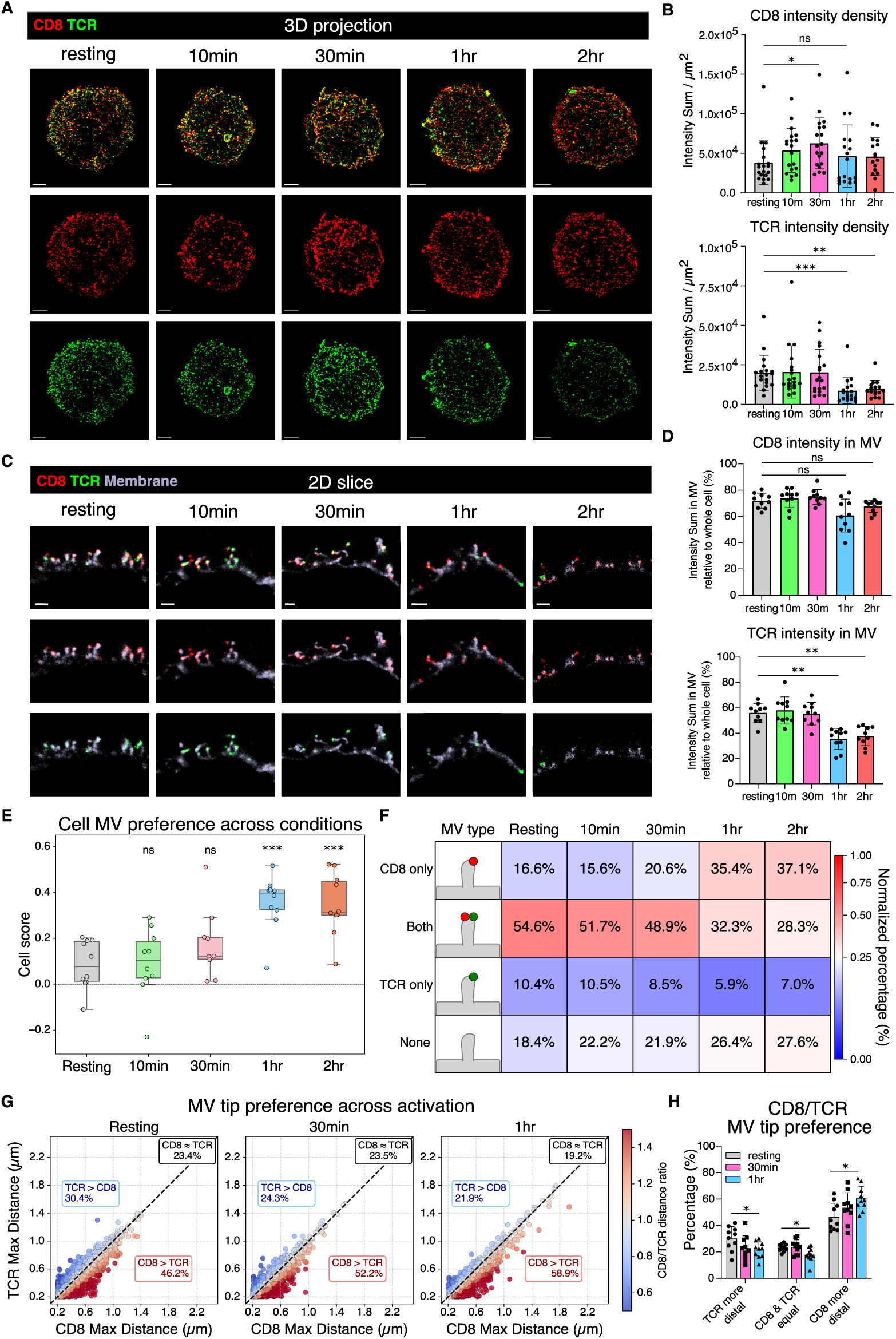
TCR is depleted from microvilli after activation, whereas CD8 is retained. OT-I T cells were stimulated with pMHC-coated magnetic beads for the indicated times. **(A)** 3D ExM images of cells stained for CD8 (red) and TCR (green), acquired and displayed with identical settings. Scale bar, 2 µm. **(B)** CD8 and TCR cluster intensity density (total cluster intensity ÷ cell surface area) [*n* = 19 cells (resting, 10 min, and 30 min), 18 (1 h), and 16 (2 h); each pooled from three mice]. **(C)** 2D slices of the cells in (A) showing CD8 and TCR in WGA-labeled microvilli (purple). Scale bar, 0.5 µm. **(D)** Fraction of total CD8 and TCR cluster intensity located in microvilli. **(E)** Per-cell score of CD8 versus TCR preference for microvilli (>0, CD8 preference; <0, TCR preference); box plots as in Fig. 1E. **(F)** Mean percentage of microvilli in each occupancy category (CD8 only, CD8⁺TCR⁺, TCR only, or neither), shaded from red (100%) to blue (0%). **(G)** Position of the most distal TCR and CD8 cluster in each CD8⁺TCR⁺ microvillus at rest, 30 min, and 1 h, colored by CD8:TCR distance ratio as in Fig. 2G. **(H)** Distance-ratio categories from (G). **(D to H)** *n* = 10 cells per time point (pooled from three mice at rest and two for activated time points; resting cells are those in Fig. 2, D to G). Bars show mean ± SD. Comparisons versus resting: Kruskal-Wallis test with Dunn’s multiple comparisons (B and D), Welch’s *t* test with Bonferroni correction (E), and Brown-Forsythe and Welch ANOVA with Dunnett’s T3 multiple comparisons (H). \**P* < 0.05, \*\**P* < 0.01, \*\*\**P* < 0.001; n.s., not significant.

A similar pattern of selective TCR loss occurred on microvilli. The number of microvilli-associated TCR clusters declined markedly at 1 h and 2 h, whereas microvillar CD8 cluster counts decreased only slightly at 1 h and returned to baseline by 2 h (**Fig. 3C; fig. S6D**). Likewise, both the fraction of total TCR intensity and the volumetric overlap of TCR with microvilli dropped significantly at 1 h and 2 h, whereas CD8 remained stable (**Fig. 3D; fig. S6F**). Because microvillar receptor cluster volumes and overall microvillar density remained constant on cells subjected to different stimulation durations (**fig. S6, E and G**), this decrease reflects a genuine loss of TCR clusters from microvilli rather than cluster shrinkage or microvillar retraction.

To profile this remodeling across individual microvilli, we categorized microvilli by receptor occupancy over time. Between rest and 1 h, the proportions of TCR-only and CD8⁺TCR⁺ microvilli decreased from 10.4% to 5.9% and from 54.6% to 32.3%, respectively, whereas CD8-only microvilli more than doubled from 16.6% to 35.4% and receptor-free (“empty”) microvilli rose from 18.4% to 26.4% (**Fig. 3F**). Within the remaining CD8⁺TCR⁺ microvilli, TCR cluster numbers declined progressively while CD8 cluster numbers remained stable (**fig. S6H**). Intra-microvillar positional analysis further revealed that CD8 tip localization increased from 45.0% to 49.4% between rest and 1 h, whereas TCR tip localization declined from 37.1% to 32.6% (**fig. S6I**). Pairwise comparisons on CD8⁺TCR⁺ microvilli confirmed that CD8 occupied the more distal position in 58.9% of microvilli at 1 h, compared with 21.9% for TCR (**Fig. 3, G and H**). To integrate microvillar occupancy and microvillar tip preference into a single metric, we calculated a per-cell tip-preference score (cell score; see Materials and Methods), which confirmed a modest CD8 bias at rest that became substantially more pronounced by 1 h (**Fig. 3E**). Collectively, these data demonstrate that activation selectively depletes TCR from microvilli—particularly from their tips—while largely retaining CD8.

This selective post-activation loss of TCR is consistent with TCR down-modulation via vesicular shedding and internalization of engaged receptors (*32*, *33*), as well as trogocytic shedding of TCR-enriched microvillar particles (*25*, *34*). Functionally, clearing engaged TCR while retaining CD8 on microvillar tips may reset the T cell surface for subsequent antigen encounters and poise effector CD8⁺ T cells for serial killing.

### Synaptic recruitment drives activation-dependent depletion of microvillar TCR

We next asked whether the selective depletion of TCR from microvilli results from global receptor redistribution during immunological synapse formation. To test this, we conjugated effector OT-I T cells with MC38-OVA tumor cells for 2, 5, and 10 min and imaged receptor organization across synaptic and non-synaptic regions (**Fig. 4, A to C**). Over time, TCR clusters progressively accumulated at the synaptic contact zone, whereas CD8 clusters remained broadly distributed across the cell surface (**Fig. 4, A to C**). By 10 min, 49% of whole-cell TCR intensity was localized at the synapse, compared with only 26% for CD8 (**Fig. 4D**). Moreover, mean TCR cluster volume at the synapse increased markedly starting at 5 min, whereas synaptic CD8 cluster volume changed only modestly (**Fig. 4E**). Because sample preparation and antibody labeling protocols differed between T cell–tumor cell conjugates and isolated cells (resting and bead-activated; see Materials and Methods), absolute measurements cannot be compared directly across these two experimental setups and are instead evaluated within each setup only.

**Fig. 4.**
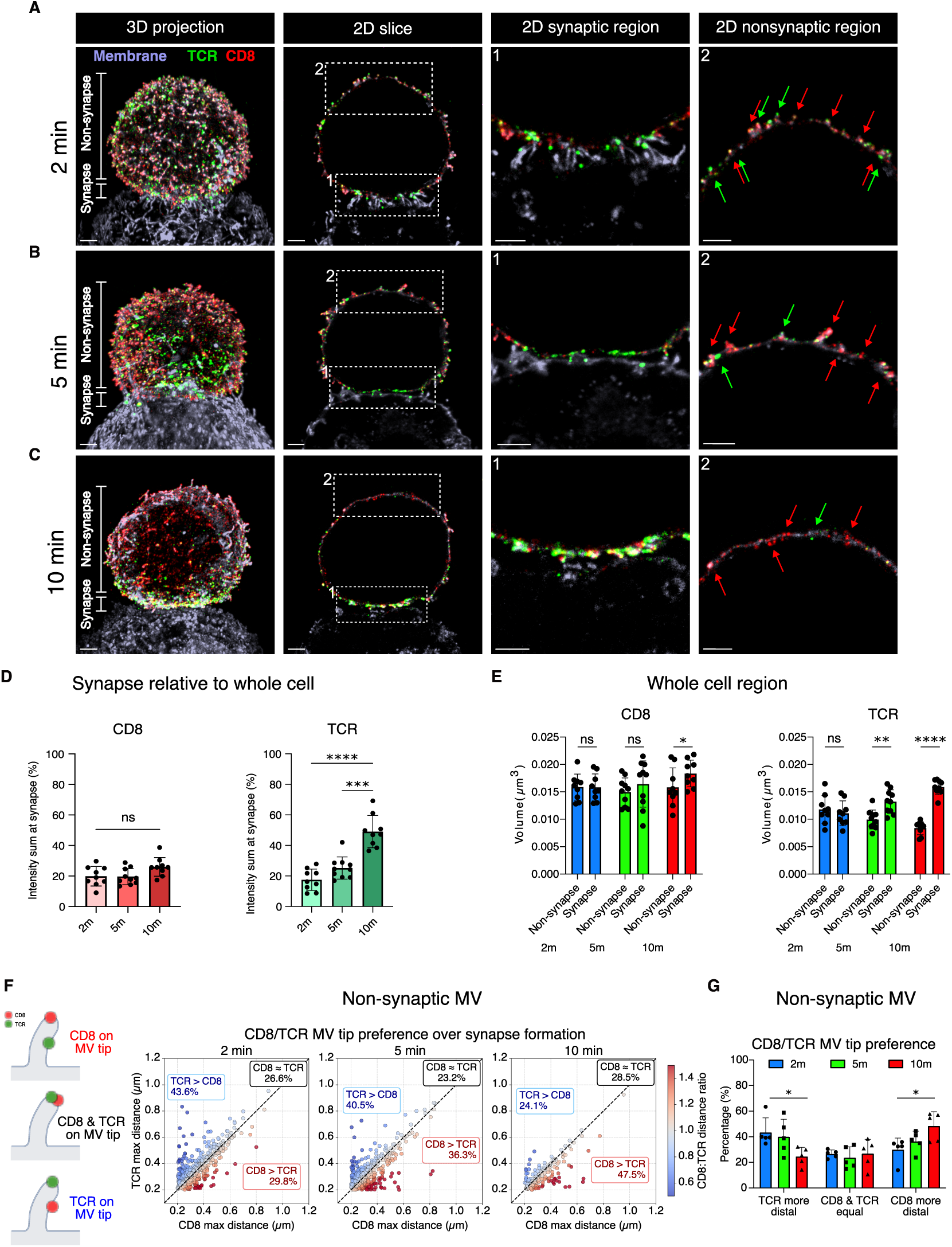
TCR is preferentially recruited to the synapse and lost from microvillar tips more than CD8. **(A to C)** 3D and 2D ExM images of OT-I T cells stained for CD8 (red) and TCR (green) after conjugation with MC38-OVA cells (WGA, purple) for 2 (A), 5 (B), and 10 min (C). Insets show the synaptic (1) and non-synaptic (2) regions (green arrows, TCR; red arrows, CD8). Scale bars, 1 µm. **(D)** Fraction of whole-cell CD8 and TCR intensity located at the synapse. **(E)** Mean CD8 and TCR cluster volume at synaptic versus non-synaptic regions, per cell; paired *t* test, synaptic versus non-synaptic clusters at each time point. **(D and E)** *n* = 9 (2 min), 10 (5 min), and 9 (10 min) cells pooled from two mice. Bars show mean ± SD. **(F)** Position of the most distal TCR and CD8 cluster in each CD8⁺TCR⁺ microvillus, colored by CD8:TCR distance ratio as in Fig. 2G. **(G)** Distance-ratio categories from (F). **(F and G)** *n* = 5 cells per time point pooled from two mice. Bars show mean ± SD. Kruskal-Wallis test with Dunn’s multiple comparisons (D and G). \**P* < 0.05, \*\**P* < 0.01, \*\*\**P* < 0.001, \*\*\*\**P* < 0.0001; n.s., not significant.

In non-synaptic regions of the T cell, TCR was progressively depleted from microvilli, whereas CD8 was largely retained (**Fig. 4, A to C; fig. S7A**). By 10 min, non-synaptic TCR cluster volume overlap with microvilli decreased to 47% of its 2 min level, compared with 65% for CD8 (**fig. S7B**). Because neither non-synaptic microvillar receptor cluster volume nor non-synaptic microvillar density changed during synapse formation (**fig. S7, C and D**), this reduction reflects a loss of TCR clusters from non-synaptic microvilli rather than cluster shrinkage or microvillar retraction. On non-synaptic CD8⁺TCR⁺ microvilli, the mean number of TCR clusters decreased from 1.8 at 2 min to 1.4 at 10 min, whereas CD8 cluster counts showed no significant change (1.8 vs. 1.7 clusters; **fig. S7E**). Concurrently, CD8 became increasingly biased toward microvillar tips relative to TCR as synapse formation progressed (**Fig. 4, F and G**).

Together, these results demonstrate that TCR is selectively recruited to the immunological synapse and depleted from non-synaptic microvilli, whereas the majority of CD8 remains stably associated with microvilli throughout T cell activation, undergoing only modest local accumulation at the synapse. This spatial remodeling generates distinct receptor compositions on synaptic versus non-synaptic microvilli during T cell–target cell conjugation.

### CD8 is required for productive TCR signaling

To determine the functional role of microvillar CD8 during antigen detection, we performed live-cell TIRF synaptic contact mapping (TIRF-SCM) (*8*) on OT-I T cells interacting with supported lipid bilayers (SLBs) presenting cognate pMHC-I (SIINFEKL, N4), ICAM-1, and an incorporated layer of streptavidin-conjugated quantum dots (QDs; ∼16 nm diameter) (**Fig. 5A**). During antigen surveillance, T cell microvilli probe the SLB and establish sites of close membrane apposition where TCRs engage pMHC-I. At these sites, the intermembrane gap narrows to ∼13–15 nm, matching the dimensions of the TCR–pMHC-I complex, which sterically excludes QDs and generates dark spots termed microvillar footprints (MV FPs) (**Fig. 5A**, dark gray). Upon activation, the T cell spreads rapidly across the SLB, extending its plasma membrane outward as new close contacts form. This whole-cell spreading displaces QDs laterally, producing a global reduction in QD fluorescence across the entire cell contact region (**Fig. 5A**, light gray). T cells were labeled with fluorescent antibodies against CD8 and TCR to simultaneously track receptor clustering and MV FP dynamics.

**Fig. 5.**
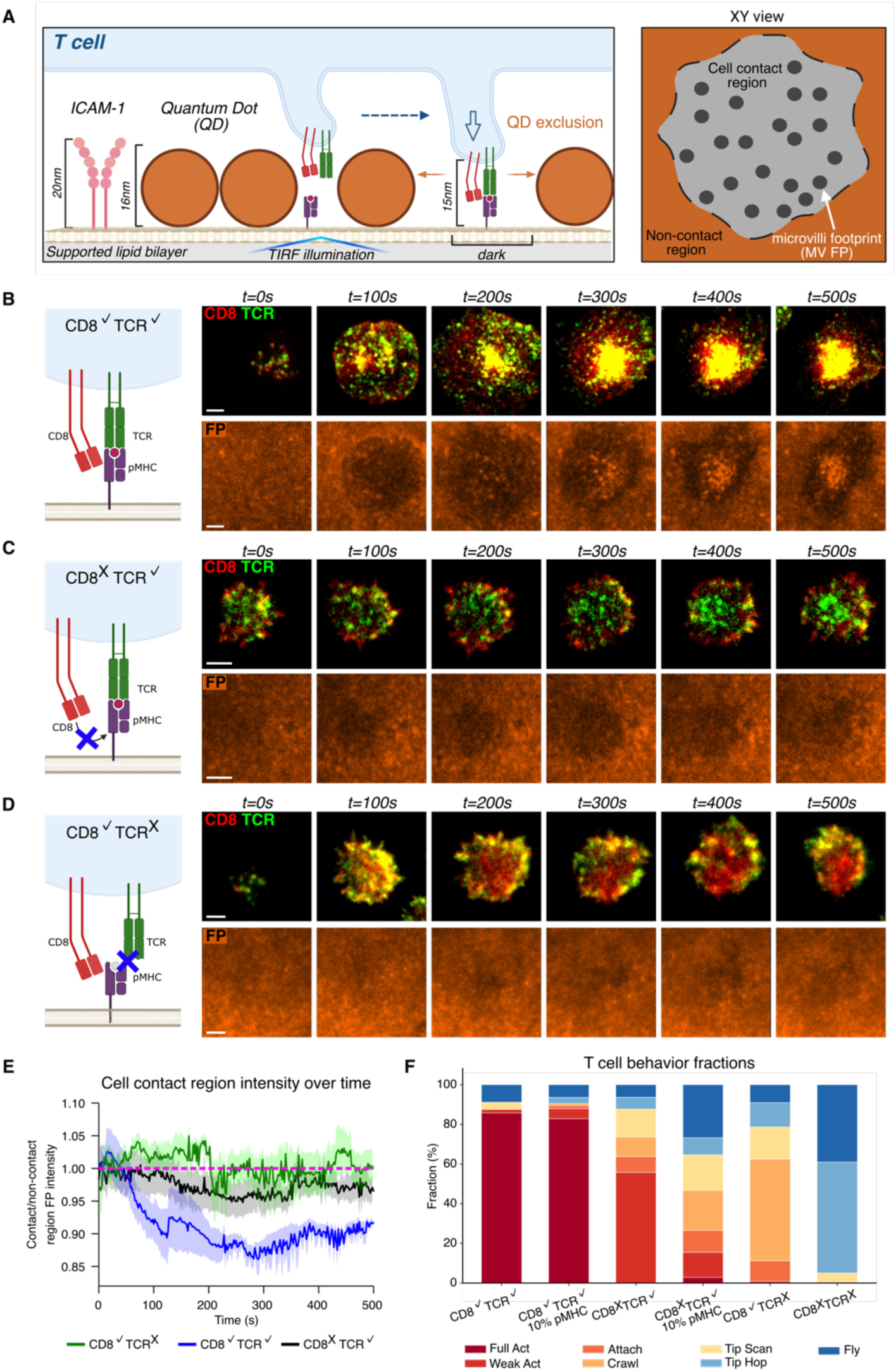
CD8 is required for full TCR activation on supported lipid bilayers. **(A)** Schematic of TIRF-based synaptic contact mapping (TIRF-SCM). T cells interact with a supported lipid bilayer (SLB) presenting pMHC and ICAM-1; quantum dots (QDs, orange) on the SLB are excluded from close membrane contacts, producing dark microvillar footprints (MV FPs). The dotted line separates the segmented cell contact region (contact in) from the surrounding region (contact out). Conditions: CD8^✓^TCR^✓^ (OT-I, non-blocking anti-CD8), CD8^✗^TCR^✓^ (OT-I, blocking anti-CD8), CD8^✓^TCR^✗^ (C57BL/6, non-blocking anti-CD8), and CD8^✗^TCR^✗^ (C57BL/6, blocking anti-CD8). **(B to D)** TIRF-SCM time-lapse images of T cells stained for CD8 (red) and TCR (green) under CD8^✓^TCR^✓^ (B), CD8^✗^TCR^✓^ (C), and CD8^✓^TCR^✗^ (D) conditions. Scale bar, 2 µm. **(E)** Cell contact region intensity (mean contact ÷ non-contact QD fluorescence) over time for CD8^✓^TCR^✓^ (blue), CD8^✗^TCR^✓^ (black), and CD8^✓^TCR^✗^ (green) cells (*n* = 6 cells pooled from two mice per condition); mean ± SEM. **(F)** Fraction of cells showing activation (full activation, weak activation), stable interaction (attach, crawl, tip-scan), or minimal interaction (tip-hop, fly) at standard and 10% pMHC density. CD8^✓^TCR^✓^: *n* = 48 (standard) and 57 (10%) cells; CD8^✗^TCR^✓^: *n* = 72 and 49 cells; each pooled from three mice. CD8^✓^TCR^✗^: *n* = 92 cells pooled from three mice. CD8^✗^TCR^✗^: *n* = 143 cells pooled from four mice.

We analyzed OT-I T cell behavior at 0.5 frames per second across four functional conditions (**Fig. 5B-D**): (1) T cells stained with a non-blocking anti-CD8α antibody (clone 53-6.7), in which both CD8 and TCR are functional (CD8^✓^TCR^✓^); (2) T cells stained with a blocking anti-CD8β antibody (clone 53-5.8) that disrupts CD8–pMHC-I binding (CD8^✗^TCR^✓^); (3) effector polyclonal C57BL/6 CD8⁺ T cells stained with non-blocking anti-CD8α, which possess functional CD8 but lack N4-reactive TCRs (CD8^✓^TCR^✗^); and (4) polyclonal C57BL/6 CD8⁺ T cells stained with blocking anti-CD8β, rendering both interactions non-functional (CD8^✗^TCR^✗^).

When both receptors were functional (CD8^✓^TCR^✓^), T cells spread broadly, formed TCR and CD8 microclusters that migrated centripetally into a central supramolecular activation cluster (cSMAC), and strongly excluded QDs across the cell contact region (**Fig. 5A**, light gray area), indicative of tight synaptic adhesion (**Fig. 5B**; **movie S4**). Selective CD8 blockade (CD8^✗^TCR^✓^) impaired cell spreading and cSMAC assembly and resulted in markedly weaker QD exclusion across the contact zone (**Fig. 5C**; **movie S5**). These observations indicate that although TCR can engage pMHC-I independently, CD8 co-engagement is required for full signaling and mature synapse formation. In the absence of cognate TCR recognition (CD8^✓^TCR^✗^), T cells adhered to the SLB without forming a cSMAC yet still generated weak QD exclusion within the contact region (**Fig. 5D**; **movie S6**), demonstrating that CD8 mediates low-level bilayer engagement independently of TCR triggering. Conversely, disrupting both CD8 and TCR binding (CD8^✗^TCR^✗^) abolished sustained T cell interaction with the SLB.

To quantify membrane apposition tightness across conditions, we calculated the contact region intensity ratio, defined as the mean QD fluorescence intensity within the segmented cell contact region divided by that of the surrounding non-contact region (**Fig. 5A**). Ratios substantially below 1 indicate tight, sustained membrane–bilayer apposition, whereas values near 1 reflect loose or transient contact. In CD8^✓^TCR^✓^ cells, tight contact was established rapidly (by ∼75 s) and sustained throughout imaging (**Fig. 5E**, blue curve). Blocking CD8 (CD8^✗^TCR^✓^) delayed adhesion onset (to ∼150 s) and produced shallower membrane apposition (**Fig. 5E**, black curve). By contrast, CD8^✓^TCR^✗^ cells displayed weak, fluctuating contact ratios hovering near 1, with transient QD exclusion discernible between ∼200 and 400 s (**Fig. 5E**, green curve), consistent with loose, dynamic bilayer probing.

We next classified single-cell activity across conditions into seven behavioral phenotypes grouped by interaction strength (**fig. S8**): activation (full activation and weak activation), stable interaction (attachment, crawling, and tip-scanning), and minimal/unstable interaction (tip-hopping and flying). Under the CD8^✓^TCR^✓^ condition, 86% of cells underwent full activation, whereas only 12% failed to activate (**Fig. 5F**). CD8 blockade (CD8^✗^TCR^✓^) eliminated full activation; instead, 56% of cells exhibited weak activation characterized by restricted spreading and smaller cSMACs, while the remainder engaged in surveillance behaviors such as attachment (8%), crawling (10%), and tip-scanning (14%) or failed to establish stable contact (12%) (**Fig. 5F**). Without cognate TCR reactivity (CD8^✓^TCR^✗^), no cells fully activated, yet 78% maintained stable SLB interactions via attachment (10%), crawling (51%), or tip-scanning (16%). When both CD8 and TCR were non-functional (CD8^✗^TCR^✗^), cells failed to arrest, predominantly exhibiting tip-hopping (56%) or flying (39%), with only 5% showing tip-scanning (**Fig. 5F**).

Because the non-blocking anti-CD8α antibody (clone 53-6.7) has been reported to stabilize CD8 into a higher-affinity conformation (*36*), we compared polyclonal C57BL/6 CD8⁺ T cells labeled without anti-CD8 (labeled TCR-only) versus with anti-CD8α (CD8 and TCR labeled) under TCR-non-reactive conditions to rule out antibody-induced adhesion artifacts (**fig. S9**, **A and B**). Both groups exhibited comparable weak contact region intensity ratios (**fig. S9C**). Although anti-CD8 labeling enhanced stable bilayer interactions, reducing the fraction of cells exhibiting minimal/unstable interactions (tip-hopping or flying) from 52% to 21%, with corresponding increases in tip-scanning (11% to 16%) and crawling (9% to 51%) (**fig. S9D**), substantial stable bilayer adhesion persisted even without anti-CD8 labeling, in sharp contrast to both the CD8-blocked condition (CD8^✗^TCR^✗^, **Fig. 5F** and **fig. S9D**) and bilayers lacking pMHC-I (**fig. S9D**). Thus, CD8 directly mediates weak engagement with pMHC-I independently of cognate TCR recognition.

Together, these findings demonstrate that CD8 establishes weak, transient adhesion independently of TCR triggering, and that its engagement is required for robust cell spreading, cSMAC assembly, and full T cell activation.

### CD8 facilitates TCR activation at reduced pMHC density

To determine whether CD8 becomes even more critical when cognate antigen is scarce, we reduced the pMHC-I density on the SLB tenfold (10% density) and compared T cell responses under non-blocking (CD8^✓^TCR^✓^) and CD8-blocking (CD8^✗^TCR^✓^) conditions (**fig. S10**). At 10% pMHC-I density, CD8^✓^TCR^✓^ cells still spread and assembled prominent cSMACs at a frequency comparable to that observed at standard antigen density (83% vs. 86%; **Fig. 5F**), generating distinct contact regions upon activation (**fig. S10C; movie S7**). However, tight membrane apposition across the contact zone was less sustained, persisting from ∼100 to 250 s rather than remaining stable from ∼75 s onward as at standard density (**fig. S10E**, blue vs. red curves). In contrast, blocking CD8 (CD8^✗^TCR^✓^) at 10% pMHC-I density severely impaired activation relative to standard density: only 13% of cells exhibited weak activation (compared with 56% at standard density), whereas the remaining population engaged in non-activating surveillance behaviors—attachment (11%), crawling (20%), and tip-scanning (18%)—or failed to establish stable bilayer contact (35%) (**Fig. 5F**; **movie S8**). Correspondingly, contact depth and synapse assembly were markedly compromised, with only shallow contact regions sustained from ∼150 s onward (**fig. S10**, **C to E**). Together, these data demonstrate that CD8 becomes increasingly indispensable for establishing tight membrane contact and driving productive TCR signaling under limiting antigen conditions.

### Microvillar footprints acquire both CD8 and TCR upon bilayer engagement

Having established the role of CD8 in T cell activation at the cellular level, we next examined the receptor composition of individual contacting microvilli during early bilayer engagement. To resolve CD8 and TCR cluster dynamics together with individual microvillar footprints (MV FPs) during initial contact and spreading, we performed live-cell TIRF-SCM imaging of effector OT-I T cells at higher temporal resolution (5 frames per second). Representative time-lapse images illustrate an OT-I T cell progressing from initial SLB contact (t = 4.6 s), marked by sparse MV FPs, to maximum cell spreading (t = 25.2 s), when MV FP numbers peaked (**Fig. 6A**). Intensity line profiles across individual MV FPs confirmed that local minima in QD fluorescence coincided with fluorescence peaks in both the CD8 and TCR channels, demonstrating that CD8 and TCR co-occupy contacting microvillar tips (**Fig. 6B**).

**Fig. 6.**
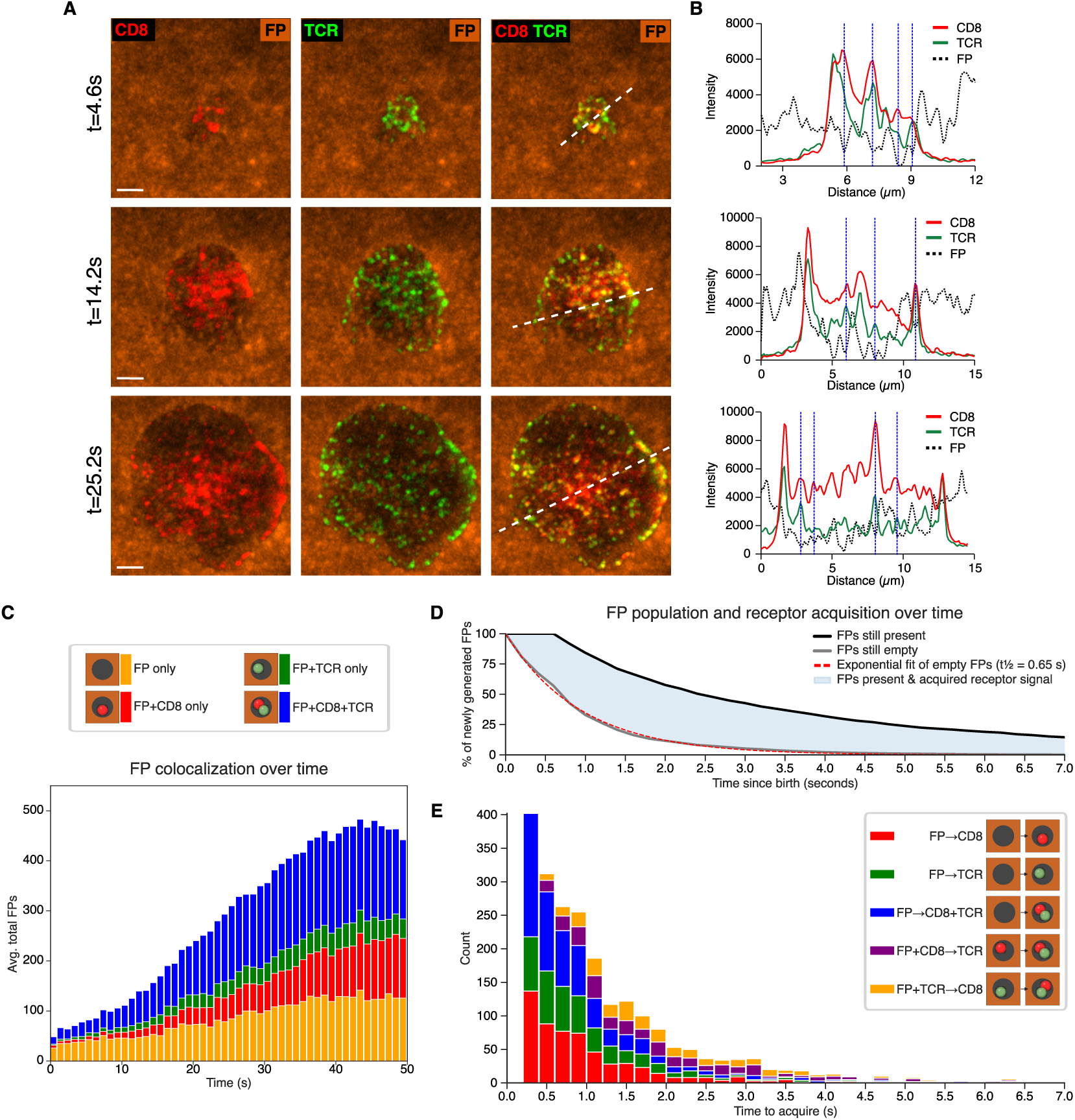
Microvilli acquire both CD8 and TCR upon bilayer engagement. **(A)** TIRF-SCM images of an OT-I T cell stained for CD8 (red) and TCR (green) at the onset of MV FP formation (4.6 s), during spreading (14.2 s), and at maximum spreading (25.2 s). MV FPs appear dark on the orange QD background. Scale bar, 2 µm. **(B)** Intensity profiles of CD8 (red), TCR (green), and QDs (black) along the dotted lines in (A); blue lines mark MV FP minima that coincide with CD8 and TCR peaks. **(C)** Percentage of MV FPs containing neither receptor (yellow), CD8 only (red), TCR only (green), or both (blue) over time in 1-s bins, pooled across cells; bar height shows the mean total number of FPs per bin. **(D)** Fate of newly formed, “empty” FPs lacking receptor signal at onset: percentage still tracked (black) and still receptor-free (gray) versus time since formation, normalized to the starting number. FPs leave the empty population when they acquire receptor or their track ends; blue shading shows FPs that acquired receptor. Red dashed line, single-exponential fit to the still-empty curve (*t*½ = 0.65 s, R² = 0.99). **(E)** Order of receptor acquisition by newly formed, receptor-free FPs in 0.2-s bins, pooled across cells: CD8 first (red), TCR first (green), or both together (blue), and single-positive FPs that later acquired the second receptor (purple, CD8 then TCR; yellow, TCR then CD8). **(C to E)** *n* = 3 cells from one mouse; (D and E) 2129 newly formed FPs.

To quantify receptor occupancy within microvillar contacts over time, we segmented and tracked individual MV FPs alongside CD8 and TCR clusters, classifying each footprint at every frame as receptor-free (“empty”), CD8⁺ only, TCR⁺ only, or CD8⁺TCR⁺ (**Fig. 6C; movie S9**). To focus on early antigen recognition events, we restricted tracking to the first 50 s after initial cell–bilayer contact, spanning from initial footprint formation to shortly after maximum cell spreading, when TCR clusters initiated centripetal movement toward the nascent cSMAC. During this 50-s window, nascent contacts formed continuously, increasing total MV FP counts while the proportion of receptor-occupied footprints rose from ∼46% within the first second to ∼70% by the end of the tracking window (**Fig. 6C**). Throughout this period, CD8⁺TCR⁺ footprints constituted the predominant occupied population compared with CD8⁺-only or TCR⁺-only footprints (**Fig. 6C**). Notably, total CD8⁺ footprints (CD8⁺ only and CD8⁺TCR⁺ combined) outnumbered total TCR⁺ footprints across nearly all time points, with the CD8⁺:TCR⁺ footprint ratio increasing from ∼1.0 at initial contact to ∼1.4 by 40–50 s—driven by a steady accumulation of CD8⁺-only footprints while TCR⁺-only footprints plateaued (**Fig. 6C**). This predominance of CD8⁺ over TCR⁺ MV FPs aligns with our NanoMAP measurements showing constitutive CD8 enrichment on microvilli (**Fig. 2D**) and a stronger bias toward microvillar tips relative to TCR (**Fig. 2G**).

We next determined the temporal sequence of receptor recruitment within nascent microvillar contacts by following individual footprint trajectories from onset. Based on their initial receptor occupancy at formation, footprint trajectories were classified as born “empty” (44.4%), CD8⁺ only (16.7%), TCR⁺ only (9.1%), or CD8⁺TCR⁺ (29.8%) (**fig. S11A**). Footprints born empty acquired receptors rapidly: half became receptor-occupied within 0.65 s (t½ = 0.65 s), and virtually none remained empty by the end of the tracking window (**Fig. 6D**). Among newly formed empty footprints that acquired receptors, 45% recruited CD8 and TCR simultaneously (within the 0.2-s frame interval), whereas 34% acquired CD8 first and 20% acquired TCR first (**Fig. 6E**). Following the subsequent fate of single-positive footprints revealed that most progressed to dual occupancy: 52.1% of CD8-first and 60.4% of TCR-first footprints later acquired the complementary receptor during the tracking window (**fig. S11B**). Consequently, sequentially assembled CD8⁺TCR⁺ footprints arose from both recruitment pathways in comparable proportions (**fig. S11C**).

Together, these results show that microvillar contacts either engage the bilayer already co-occupied by CD8 and TCR or rapidly acquire both receptors upon contact (**fig. S11, A and C**). Across all tracked MV FPs during initial contact and spreading, 74.5% reached a CD8⁺TCR⁺ state by the end of tracking (**fig. S11A**). Thus, CD8⁺TCR⁺ co-occupancy represents the predominant state of engaged microvilli, achieved either at contact onset or through rapid stepwise recruitment.

### CD8–TCR co-engagement is required for microvillar close contacts

As microvilli contact the SLB, they either already carry both CD8 and TCR or rapidly recruit both receptors, bringing them within molecular interaction range of pMHC-Is on the bilayer. Upon cognate antigen recognition, TCR and CD8 co-engage pMHC-I to form a trimolecular complex that stabilizes the microvillar contact. According to the kinetic-segregation model (*14*, *15*), narrowing the intermembrane gap to ∼13–15 nm at these close contacts sterically excludes bulky phosphatases such as CD45, shifting the local kinase–phosphatase balance toward Lck to initiate TCR signaling. However, how CD8 and TCR coordinate to establish and stabilize these close contacts to initiate signaling remains unclear.

To dissect the respective roles of CD8 and TCR in generating and stabilizing microvillar close contacts, we performed live-cell TIRF-SCM tracking of CD8 and TCR microclusters at 0.5 frames per second (2-s intervals) and measured their associated microvillar contact depth across three functional conditions: CD8^✓^TCR^✓^, CD8^✗^TCR^✓^, and CD8^✓^TCR^✗^ (**Fig. 7A**; **fig. S12**, **A to C**). Single-cluster tracking recapitulated our whole-cell observations: in CD8^✓^TCR^✓^ cells, CD8 and TCR clusters proliferated during peak spreading and migrated centripetally to assemble a cSMAC (**fig. S12A, movie S10**, left panel); in CD8^✗^TCR^✓^ cells, centripetal cluster migration was impaired (**fig. S12B, movie S10,** middle panel); and in CD8^✓^TCR^✗^ cells, cells exhibited modest spreading without cSMAC formation (**fig. S12C, movie S10,** right panel).

**Fig. 7.**
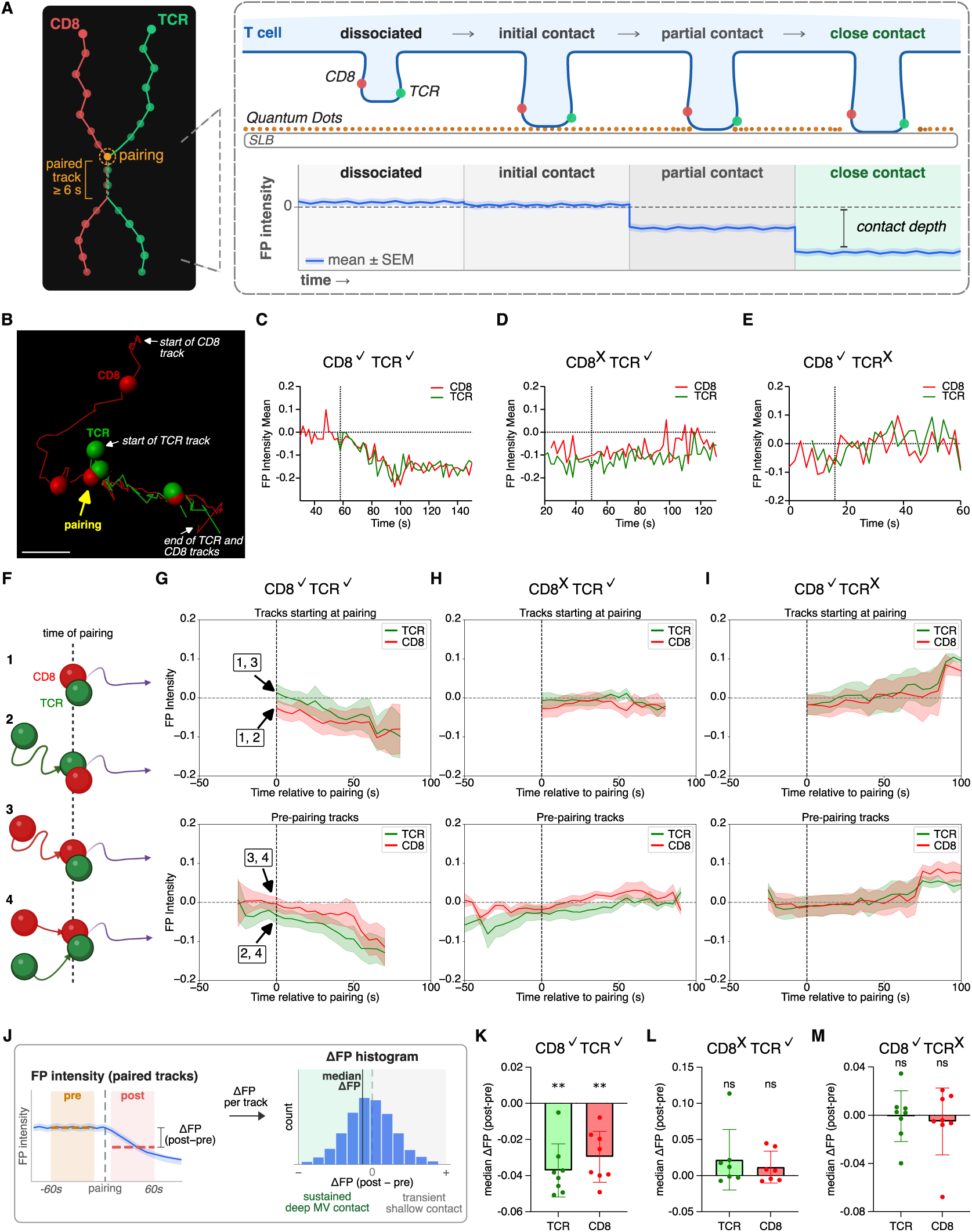
Co-engagement of CD8 and TCR with pMHC deepens and sustains microvillar contact. **(A)** Schematic of the paired-track analysis. CD8 (red) and TCR (green) tracks were classified as paired if they colocalized for ≥6 s, and MV FP intensity (from QD fluorescence) was measured along each paired track. MV FP intensity reports contact depth: as a microvillus progresses from initial to partial to close contact with the SLB, it excludes more QDs, and FP intensity decreases. **(B)** Example of a CD8 track (red) pairing with a TCR track (green) for ≥6 s. Scale bar, 0.5 µm. **(C to E)** Individual paired CD8 and TCR tracks with normalized FP intensity measured over their lifetime for CD8^✓^TCR^✓^ (C), CD8^✗^TCR^✓^ (D), and CD8^✓^TCR^✗^ (E); dotted lines, time of pairing and FP intensity of 0. **(F)** Possible pairing scenarios for CD8 (red) and TCR (green): (1) CD8 and TCR tracks are paired at track onset, (2) CD8 joins a pre-existing TCR track, (3) TCR joins a pre-existing CD8 track, and (4) pre-existing CD8 and TCR tracks pair. **(G to I)** Normalized MV FP intensity of paired CD8 and TCR tracks starting at pairing (top) or pre-pairing (bottom), aligned to pairing (*t* = 0), for CD8^✓^TCR^✓^ (G), CD8^✗^TCR^✓^ (H), and CD8^✓^TCR^✗^ (I); numbers indicate the scenarios in (F) that contribute to each track pool. Intensities were averaged per track in 5-s bins and then per cell; mean ± SEM across cells. **(J)** Schematic of the ΔFP analysis. For pre-pairing tracks, ΔFP is the change in mean FP intensity from before (−60 to −3 s) to after (3 to 60 s) pairing; ΔFP < 0 indicates sustained, deep MV contact and ΔFP > 0 transient, shallow contact. **(K to M)** Median ΔFP per cell for CD8^✓^TCR^✓^ (K), CD8^✗^TCR^✓^ (L), and CD8^✓^TCR^✗^ (M); bars show mean ± SD. Two-tailed Wilcoxon signed-rank test of per-cell medians versus 0. Sample sizes [CD8 and TCR tracks starting at pairing and pre-pairing in (G) to (I); tracks in (K) to (M)]: CD8^✓^TCR^✓^, *n* = 8 cells pooled from two mice (243 CD8 and 305 TCR start at pairing, 464 CD8 and 356 TCR pre-pairing; 315 CD8 and 215 TCR for ΔFP); CD8^✗^TCR^✓^, *n* = 7 cells pooled from two mice (282 and 412, 670 and 628; 453 and 383); CD8^✓^TCR^✗^, *n* = 8 cells from one mouse (609 and 747, 978 and 975; 616 and 557). **P < 0.01; n.s., not significant.

To examine microvillar contacts during initial antigen recognition prior to cSMAC assembly, we identified individual receptor tracks that colocalized with a cluster of the complementary receptor for at least three consecutive frames (≥6 s) at any point during their lifetime (termed “paired tracks”) and quantified their associated contact depth (**Fig. 7A**; **fig. S12D**; **movie S11**). Contact depth was measured from the QD fluorescence intensity within each receptor cluster mask normalized to the surrounding non-contact region, referred to here as footprint (FP) intensity (**Fig. 7A**). Based on FP intensity, microvillar bilayer interactions span four progressive states (**Fig. 7A**): (1) dissociated, in which CD8 and TCR clusters enter the TIRF field just before microvillar contact without excluding QDs, keeping FP intensity near baseline (∼0); (2) initial contact, in which the microvillus touches the SLB without cognate TCR–pMHC-I engagement, inducing limited, transient QD exclusion and minor fluctuations in FP intensity; (3) partial contact, in which TCR engages cognate pMHC-I prior to stable trimolecular complex assembly, producing intermediate QD exclusion and a shallow footprint; and (4) close contact, in which both CD8 and TCR engage cognate pMHC-I, stabilizing tight membrane apposition that sterically excludes QDs and yields a deep footprint.

We next evaluated pairing-dependent changes in contact depth across the three functional conditions (**Fig. 7, C to E**). In individual paired tracks, FP intensity dropped markedly following receptor pairing under the CD8^✓^TCR^✓^ condition (**Fig. 7, B and C**), whereas no sustained decrease occurred under either CD8^✗^TCR^✓^ or CD8^✓^TCR^✗^ conditions (**Fig. 7, D and E**). To analyze this behavior across all tracks, we aligned each paired track to its time of pairing (t = 0) and separated trajectories into two subsets: tracks already paired at onset (“start at pairing”) and tracks detected prior to pairing (“pre-pairing”) (**Fig. 7F**; **fig. S12E**). For each subset, mean FP intensity was averaged per cell and then averaged across cells (**Fig. 7, G to I**). When both receptors were functional (CD8^✓^TCR^✓^), CD8–TCR pairing was followed by a sustained decrease in FP intensity for both receptors across both track subsets, reflecting the formation of persistent microvillar close contacts (**Fig. 7G**). By contrast, blocking CD8 (CD8^✗^TCR^✓^) abolished this post-pairing drop in FP intensity for both receptors, indicating a failure to establish stable close contacts (**Fig. 7H**). Similarly, when TCR was non-reactive (CD8^✓^TCR^✗^), FP intensity remained near baseline after pairing (**Fig. 7I**).

To quantify the extent of contact deepening upon pairing, we computed ΔFP—the difference between mean normalized FP intensity after pairing (3 to 60 s) and before pairing (−60 to −3 s)—for each pre-pairing track (**Fig. 7J**). Negative ΔFP values indicate contact deepening (formation of close contacts), whereas values near 0 indicate unchanged contact depth. Under the CD8^✓^TCR^✓^ condition, 76.7% of TCR tracks and 65.7% of CD8 tracks exhibited contact deepening (ΔFP < 0), with per-cell median ΔFP values significantly below 0 (**Fig. 7K**; **fig. S12G**). Blocking CD8 (CD8^✗^TCR^✓^) shifted median ΔFP toward slightly positive values and reduced the fraction of deepening tracks to 46.2% for TCR and 48.1% for CD8 (**Fig. 7L**; **fig. S12H**). Under the CD8^✓^TCR^✗^ condition, median ΔFP values remained near 0 for both TCR and CD8, with deepening fractions of 47.4% and 50.0%, respectively (**Fig. 7M**; **fig. S12I**). Across conditions, per-cell median ΔFP differed significantly from 0 only when both CD8 and TCR were functional (**Fig. 7, K to M**; **fig. S12F**).

Together, these results demonstrate that neither CD8–pMHC-I nor TCR–pMHC-I engagement alone is sufficient to sustain microvillar close contacts; rather, cooperative co-engagement of both CD8 and TCR with pMHC-I is required for forming and sustaining these close contacts.

### TCR engagement with pMHC-I in the absence of CD8 generates partial contacts

Next, we assessed the independent contributions of CD8 and TCR to contact depth and stability by examining footprint intensity prior to receptor pairing. In the CD8^✓^TCR^✓^ condition, pre-pairing CD8 tracks exhibited FP intensities hovering near baseline (∼0), whereas pre-pairing TCR tracks formed shallow contacts that persisted for more than 10 s before pairing; upon pairing, FP intensity for both receptors progressively decreased (**Fig. 7G**, bottom). Notably, TCR-associated shallow contacts were also observed under the CD8^✗^TCR^✓^ condition, where they persisted for more than 50 s prior to pairing (**Fig. 7H**, bottom), demonstrating that TCR–pMHC-I engagement alone can sustain partial contacts. Antibody blockade of CD8 likely reduces the efficiency of stable receptor pairing, thereby prolonging the duration over which TCR clusters maintain partial contacts before successfully pairing with a CD8 cluster. Together, these observations indicate that TCR–pMHC-I engagement in the absence of CD8 generates partial contacts capable of persisting for tens of seconds, consistent with our whole-cell observations under CD8 blockade in which attenuated TCR centralization and partial cSMAC assembly still occurred (**Fig. 5, C and F**). Since our analysis assessed these TCR-mediated partial contacts only qualitatively, targeted studies will be needed to determine their stability, lifetime, and functional consequences.

Intriguingly, comparing the two track subsets revealed a striking “flipped” pattern at the onset of pairing (t = 0). Whereas pre-pairing tracks exhibited higher (less negative) mean FP intensity for CD8 than for TCR at pairing (**Fig. 7G**, bottom), tracks starting at pairing displayed higher initial mean FP intensity for TCR than for CD8 (**Fig. 7G**, top). This inversion is explained by the distinct pairing scenarios contributing to the “start at pairing” pool (**Fig. 7F**, scenarios 1–3): (1) CD8 and TCR tracks originate simultaneously at pairing (scenario 1), in which both receptors share the same initial FP intensity and thus do not separate; (2) a newly detected CD8 cluster joins a pre-existing TCR track (scenario 2), inheriting the deeper, TCR-mediated partial contact (lower FP intensity); and (3) a newly detected TCR cluster joins a pre-existing CD8 track (scenario 3), initiating on the baseline contact associated with CD8 (higher FP intensity). Because scenarios 2 and 3 assign each newly appearing receptor the contact depth already established by its pre-existing partner, TCR tracks starting at pairing exhibit higher average FP intensity than CD8 tracks starting at pairing. Notably, this same flipped pattern was preserved under the CD8^✗^TCR^✓^ condition (**Fig. 7H**, top vs. bottom), further confirming that cognate TCR–pMHC-I engagement independently establishes partial contacts.

By contrast, CD8 clusters alone did not generate detectable footprints in the absence of TCR engagement, as pre-pairing CD8 FP intensity remained near baseline (∼0) under both CD8^✓^TCR^✓^ and CD8^✓^TCR^✗^ conditions (**Fig. 7, G and I**, bottom), resembling the dissociated or initial contact states. Although single-cluster tracking cannot directly report whether individual CD8 clusters are bound to pMHC-I, our whole-cell TIRF-SCM measurements demonstrate that CD8 mediates pMHC-I-dependent bilayer adhesion in the absence of cognate TCR recognition (**Fig. 5, D to F**; **fig. S9**). Given the rapid binding kinetics of CD8–pMHC-I interactions (*37*), CD8 clusters within microvillar contacts almost certainly engage pMHC-I transiently; the absence of a measurable FP drop likely reflects interactions that are either too brief to resolve at our time resolution or too conformationally flexible to constrain the intermembrane gap below ∼13–15 nm and sterically exclude QDs.

Collectively, these results demonstrate that CD8 and TCR independently mediate intermediate modes of bilayer interaction, forming initial contacts and partial contacts, whereas sustained microvillar close contacts are achieved only when both receptors cooperatively engage pMHC-I.

## Discussion

Microvilli actively probe antigen-presenting surfaces and serve as pre-assembled sensory hubs enriched with key signaling machinery, including TCR, CD4, CD2, Lck, and LAT (*9–12*, *27*). Although the coreceptor CD8 is well known to stabilize the CD8–TCR–pMHC-I trimolecular complex during T cell activation, its nanoscale organization relative to microvilli and its role during antigen surveillance have remained unclear. Here, we integrated super-resolution imaging (NanoMAP) with live-cell TIRF synaptic contact mapping (TIRF-SCM) to define the spatial and dynamic behavior of CD8 across T cell microvilli. We demonstrate that CD8 is constitutively enriched on microvilli and moves largely independently of TCR clusters prior to antigen encounter. Upon activation, microvillar TCR is selectively depleted, whereas CD8 is largely retained. This constitutive enrichment on microvilli enables CD8 to engage pMHC-I during antigen scanning, establishing weak, transient membrane contacts, independently of TCR triggering, and prime microvilli for productive TCR signaling, particularly when cognate antigen is scarce.

Prior to antigen encounter, CD8 is enriched on microvilli to a greater extent than canonical microvillar-associated receptors such as CD62L and TCR (**Fig. 1**). By contrast, TCR is only modestly enriched on microvilli and associates with them transiently (**Fig. 1**; **Fig. 2, H to J; fig. S2; fig. S4**), consistent with lattice light-sheet microscopy (LLSM) studies showing that TCR patches move independently of microvillar topography (*13*). One methodological limitation of NanoMAP is its lateral spatial resolution (∼60 nm at 4.3× expansion), which is lower than that of single-molecule localization microscopy (SMLM; e.g. STORM or PALM) (*38*). Furthermore, because NanoMAP segments receptor clusters using local fluorescence signal-to-noise thresholds, unclustered receptors and dim clusters containing only a few molecules fall below the detection floor and are excluded from analysis. Consequently, monomeric TCRs and small, low-copy TCR oligomers are underrepresented in our dataset, likely leading to an underestimation of total microvillar TCR relative to single-molecule imaging methods. Together with differences in illumination geometry between whole-cell 3D imaging and basal-plane multi-angle TIRF, this sensitivity threshold likely explains why earlier SMLM studies reported stronger microvillar TCR enrichment (*11*, *12*). Despite these caveats, the stark contrast between the constitutive microvillar enrichment of CD8 and the broader surface distribution of TCR remains clear.

Our NanoMAP measurements show that most resting microvilli harbor CD8 clusters and that CD8 exhibits a slight positional bias toward microvillar tips relative to TCR (**Fig. 2, D to G**). Consistent with this pre-existing architecture, live-cell TIRF-SCM tracking during initial bilayer engagement revealed that CD8⁺ microvillar footprints (MV FPs) outnumbered TCR⁺ footprints at nearly all early time points (**Fig. 6C**). Although a substantial fraction of nascent footprints initially formed without detectable receptor signal (44.4%; **fig. S11A**), likely reflecting initial membrane contact prior to receptor accumulation within the TIRF detection zone, these “empty” contacts rapidly acquired CD8 and/or TCR within seconds (**Fig. 6D**), fueled by the pre-enriched receptor pools residing on microvilli. For individual contacting microvilli, cooperative engagement of pMHC-I by both CD8 and TCR was required to establish and sustain microvillar close contacts (**Fig. 7**). In the absence of CD8 engagement, TCR–pMHC-I interactions generated only shallow partial contacts and attenuated downstream activation (**Fig. 5**; **Fig. 7**). Notably, the adhesion molecule CD2 is also enriched at microvillar tips and mediates TCR-independent close contacts on glycocalyx-bearing bilayers (*9*, *10*, *12*, *27*). Because our supported lipid bilayers (SLBs) presented only pMHC-I and ICAM-1 without CD2 ligands, we could not directly evaluate the contribution of CD2; in physiological T cell–APC encounters, CD2–CD48/CD58 interactions likely act alongside CD8 to stabilize nascent microvillar contacts. Moreover, steric exclusion of the bulky phosphatase CD45 from close membrane contacts shifts the local kinase–phosphatase balance toward Lck and initiates antigen-independent TCR signaling (*10*, *14*, *15*). Because the cytoplasmic tail of CD8α directly recruits Lck (*39*), CD8 occupancy at nascent contacts provides both initial pMHC-I binding and a local pool of Lck, functionally priming microvillar initial contacts as signaling-competent structures.

The two-stage model of TCR–CD8–pMHC-I cooperative binding proposes that initial TCR–pMHC-I engagement (stage 1) triggers Lck-dependent signaling that enables CD8 to co-engage the same pMHC-I molecule, synergistically enhancing binding (stage 2) (*16*). Synthesizing our structural and dynamic findings, we propose an expanded three-stage model building on this model of CD8–TCR cooperativity during microvillar antigen surveillance (**Fig. 8**) by introducing an upstream priming stage (Stage 0). In Stage 0, enrichment at microvillar tips allows CD8 to engage pMHC-I independently of TCR as microvilli palpate the opposing surface, establishing a primed, tethered membrane contact (**Fig. 8, A and B**). In Stage 1, TCR samples pMHC-I within this CD8-primed contact. If the ligand is non-cognate, the TCR disengages and the microvillus reverts to scanning; if the ligand is cognate, TCR engagement triggers Stage 2 by incorporating pre-bound CD8 into a stabilized CD8–TCR–pMHC-I trimolecular complex that deepens microvillar contact, enhances adhesion, and drives full activation (**Fig. 8, B and C**). Concurrent engagement of multiple CD8 and TCR molecules within a shared microvillar tip likely reinforces this transition to surpass the activation threshold. Two caveats warrant mention. First, because our structural (NanoMAP) and dynamic (TIRF-SCM) datasets were acquired in separate assays across different timescales, simultaneous multicolor single-molecule tracking of CD8, TCR, and pMHC-I will be required to directly visualize individual molecules transitioning through Stages 0–2. Second, under high densities of a strong agonist such as N4, Stage 0 priming is not strictly obligatory for every contact: a subset of TCR clusters can engage pMHC-I independently to form partial contacts and subsequently pair with CD8 to establish close contacts (**Fig. 7F**, scenario 2). Targeted single-molecule and biophysical studies will be needed to quantify the relative contribution of Stage 0 priming across varying ligand affinities and antigen densities.

**Fig. 8.**
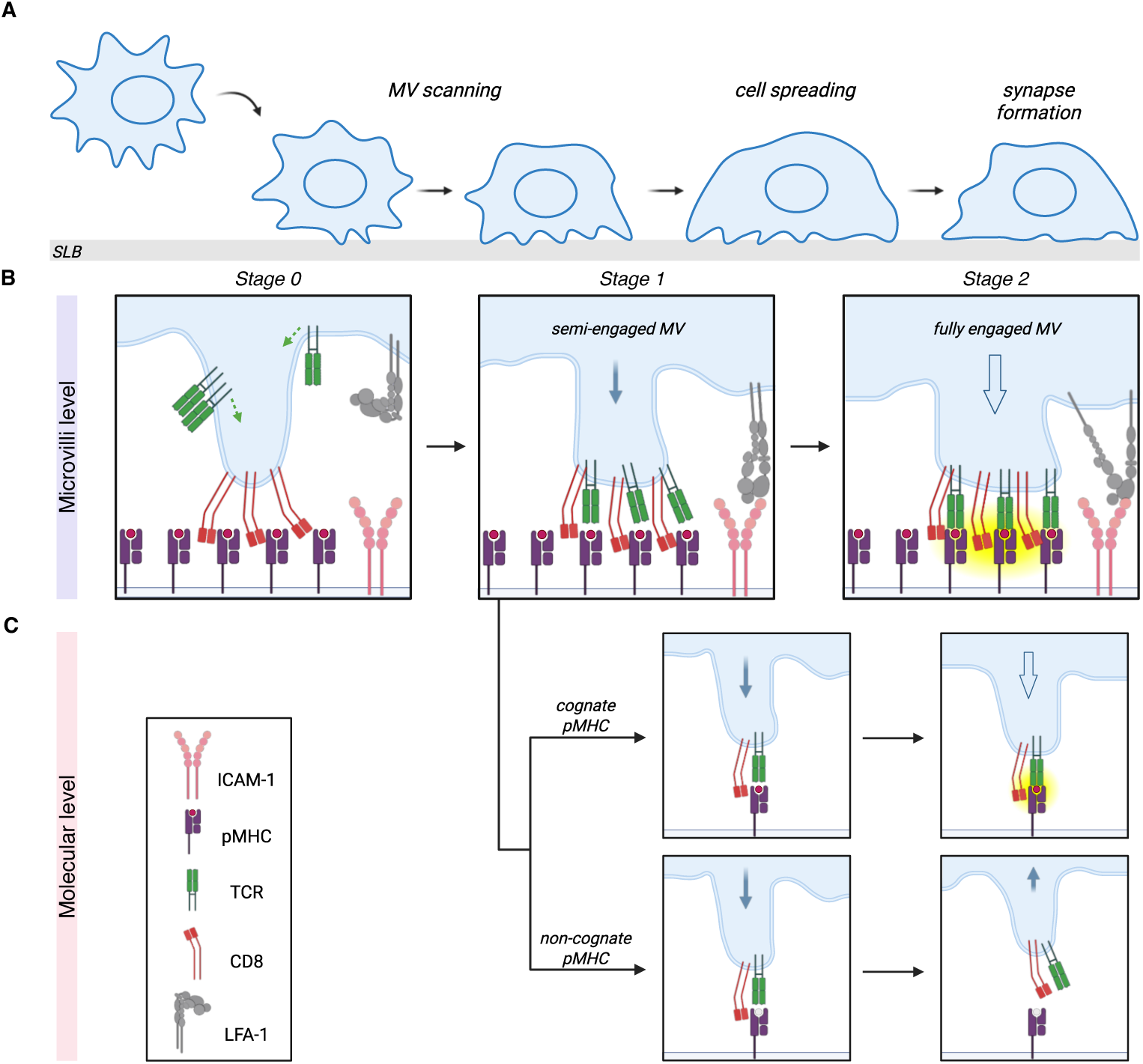
CD8 and TCR are proposed to cooperate on microvilli in three stages during antigen recognition. **(A)** Cell-level view of a CD8⁺ effector T cell on an SLB, progressing from microvillar scanning to cell spreading and synapse formation. **(B)** Microvillus-level view of the three stages. In Stage 0, CD8 nanoclusters at microvillar tips weakly engage pMHC-I, tethering the microvillus and allowing TCR to reach the tip. In Stage 1, TCR on CD8-tethered microvilli samples antigen, producing semi-engaged microvilli with shallow footprints. In Stage 2, cognate antigen recognition forms CD8–TCR–pMHC-I trimolecular complexes and fully engaged microvilli with deep footprints. **(C)** Molecular-level view of the transition from Stage 1 to Stage 2. With cognate antigen, full CD8–TCR–pMHC-I binding produces a fully engaged microvillus and downstream synapse formation. With non-cognate antigen, no further binding occurs, and the microvillus detaches and continues scanning.

This framework raises a key mechanistic question: once CD8 is bound to pMHC-I in Stage 0 and TCR engages the same pMHC-I in Stage 1, what triggers the transition into the stabilized trimolecular complex in Stage 2? During Stage 1, TCR discriminates agonist from non-agonist ligands through catch–slip bond mechanics (*16*, *40*). Because both TCR and CD8 reside on an actively probing microvillus that extends, retracts, and scans laterally across the APC surface, mechanical forces are naturally transmitted across the receptor–ligand complex. For non-cognate ligands, tensile force accelerates dissociation (slip-bond behavior), allowing the microvillus to detach and continue scanning. For cognate pMHC-I, catch-bond formation induces allosteric conformational changes across the TCR–pMHC-I complex, including shifts in the α1α2–α3 interdomain hinge angle in pMHC-I and rotation of the TCR–pMHC-I docking interface (*40*). We propose that this force-induced conformational rearrangement in the TCR-pMHC-I complex leads to a conformational change of pre-bound CD8, positioning CD8-associated Lck within catalytic proximity of CD3 ITAMs to initiate phosphorylation and Lck-dependent stabilization of the trimolecular complex.

A second mechanistic question is how CD8 is constitutively enriched and retained on microvilli. Microvilli are supported by bundled core actin filaments (*41*), yet CD8 lacks any known direct actin-binding motif, suggesting that partitioning into specialized membrane microdomains couples CD8 to the underlying microvillar architecture. Conventional CD8⁺ T cells express CD8 predominantly as a CD8αβ heterodimer, which substantially enhances TCR–pMHC avidity (*39*). Palmitoylation of the CD8β cytoplasmic tail targets CD8αβ to cholesterol- and sphingolipid-rich lipid rafts, where it associates efficiently with Lck (*39*, *42*, *43*) and co-segregates with the TCR–CD3 complex at microvillar membranes (*44*, *45*). A second, non-mutually exclusive mechanism involves tetraspanin-enriched microdomains (TEMs) (*46*): tetraspanins organize membrane proteins into functional signaling networks, and CD8 physically associates with the tetraspanin CD81, which localizes to microvillar tips and may help retain CD8 at these protrusions (*47*, *48*). Dissecting how lipid raft partitioning and TEM association individually or cooperatively maintain CD8 enrichment at microvillar tips remains an important avenue for future work.

Finally, T cell activation asymmetrically remodels receptor composition on microvilli: whereas TCR is progressively depleted from microvillar tips upon activation, CD8 remains stably retained (**Fig. 3**). Previous studies have linked activation-induced TCR shedding to clathrin- and ESCRT-mediated release of ectosomes containing ubiquitinated TCRs at the immunological synapse (*32*, *33*), as well as trogocytic molting of T cell microvillar particles (TMPs) that removes TCRs together with other microvillar membrane components (*25*, *34*). Our finding that CD8 is preserved while TCR is selectively depleted aligns with targeted sorting and removal of triggered TCRs (*32*, *33*) and argues against indiscriminate whole-cell shedding of microvillar receptors. At the same time, our imaging of OT-I–MC38-OVA conjugates reveals that synaptic and non-synaptic microvilli undergo active spatial remodeling during synapse formation, concentrating TCRs at the synaptic interface while retaining CD8 across non-synaptic protrusions (**Fig. 4; fig. S7**). Preferential trogocytic molting of these TCR-enriched synaptic microvilli would therefore naturally produce selective TCR loss while sparing CD8 on non-synaptic microvilli, leaving the T cell poised for serial antigen encounters.

In summary, our findings uncover constitutive microvillar priming as a previously unrecognized function of CD8 that complements its established role as a downstream signaling amplifier. By persistently populating microvilli, CD8 mediates weak, transient adhesion independently of cognate antigen, primes these protrusions for cooperative TCR–pMHC-I engagement, and stabilizes microvillar close contacts to drive full signaling. This mechanism becomes especially critical when cognate antigen is scarce. Modulating CD8 microvillar organization or pre-engagement interactions may therefore offer a conceptual framework for tuning T cell antigen sensitivity in immunotherapeutic design.

## Materials and Methods

### Study design

The objective of this study was to determine how the coreceptor CD8 is organized relative to T cell microvilli and how this organization contributes to antigen recognition. We used expansion microscopy–based nanoscale membrane profiling (NanoMAP) (*9*) on fixed effector OT-I CD8⁺ T cells at rest, after stimulation with pMHC-coated beads, and during conjugation with MC38-OVA tumor cells, and on resting polyclonal C57BL/6 and primary human CD8⁺ T cells. Live OT-I T cells were imaged by lattice SIM in the presence of unpulsed BMDCs under non-activating conditions, and OT-I and polyclonal C57BL/6 T cells were imaged by TIRF-based synaptic contact mapping (TIRF-SCM) on supported lipid bilayers presenting H-2Kᵇ–OVA and ICAM-1. The contributions of CD8 and TCR were dissected using blocking and non-blocking anti-CD8 antibodies, antigen-specific (OT-I) versus non-reactive (polyclonal C57BL/6) T cells, and standard versus tenfold-reduced pMHC density. Each independent experiment was performed with T cells isolated from a separate mouse; imaging data in the figure legends are therefore reported as cells pooled from the indicated number of mice, or from one mouse where indicated. Flow cytometry data are reported as independent experiments, and experiments with commercially obtained human cells are reported as experiments. Images were analyzed with standardized automated pipelines across conditions. No outliers were excluded, and no randomization or blinding was used. Sample sizes, replicates, and details of the statistical analyses are reported in the figure legends and methods.

### Mice

All mice were housed and bred at Carnegie Mellon University in accordance with Institutional Animal Care and Use Committee (IACUC) guidelines. OT-I TCR transgenic mice (BL/6-Tg(TcraTcrb)1100Mjb/J; M/F; 6 weeks or older) were used as the source of antigen-specific CD8^+^ T cells. C57BL/6 mice (M/F; 8 weeks or older) were used as a source of polyclonal CD8^+^ T cells and bone marrow for dendritic cell preparation. All experiments involving animals were approved by the Institutional Animal Care and Use Committee (IACUC) at Carnegie Mellon University and conducted in accordance with institutional guidelines.

### Cell culture

All primary cells were cultured in complete RPMI: RPMI supplemented with 10% fetal bovine serum (FBS), 100 U ml⁻¹ penicillin, 0.1 mg ml⁻¹ streptomycin, 2 mM L-glutamine, and 50 µM β-mercaptoethanol. For CD8⁺ T cells, the medium also contained 10 mM HEPES. OT-I T cells were expanded from the lymph nodes and spleens of OT-I transgenic mice: splenocytes were pulsed with 100 ng ml⁻¹ SIINFEKL peptide for 30 min at 37°C, washed three times, and combined 1:1 by cell density with lymphocytes in 25 ml medium in a T75 flask. After 48 h, 25 ml of medium containing IL-2 (final concentration 10 U ml⁻¹) was added, and cells were cultured for an additional 48–96 h before use, with IL-2 replenished every 48 h. Polyclonal CD8⁺ T cells were isolated from the lymph nodes and spleens of C57BL/6 mice using the EasySep Mouse Naïve CD8⁺ T Cell Isolation Kit (STEMCELL Technologies, 19853) and activated with Dynabeads Mouse T-Activator CD3/CD28 (Thermo Fisher, 11453D) and 30 U ml⁻¹ IL-2. After 48–72 h, medium and IL-2 were replenished, and cells were cultured for a further 48 h before use, with IL-2 added every 48 h. Bone marrow–derived dendritic cells (BMDCs) were generated from C57BL/6 bone marrow plated at 1.2–1.5 × 10⁶ cells ml⁻¹ in complete RPMI with 20 ng ml⁻¹ granulocyte–macrophage colony-stimulating factor (GM-CSF), with medium and GM-CSF replenished every 48 h. On day 5, BMDCs were differentiated with 20 ng ml⁻¹ IL-4 and then matured with 1 µg ml⁻¹ lipopolysaccharide (LPS) for at least 5 h before use. MC38-OVA tumor cells, in which OVA was stably integrated into the parental MC38 line by lentiviral transduction, were provided by Dr. Robert Eil (Oregon Health & Science University). They were cultured in DMEM supplemented with 10% FBS, 100 U ml⁻¹ penicillin, and 5 µg ml⁻¹ blasticidin and passaged at 80–90% confluency (about every 2 days).

### ExM sample preparation and imaging

For resting and activated conditions, 5 × 10⁶ live OT-I T cells per sample were isolated by Ficoll-Paque density centrifugation. Resting cells were washed with media and resuspended in 200 µl media. For activation, cells were resuspended at 1 × 10⁶ cells ml⁻¹ in OT-I media in a 6-well plate and stimulated with pMHC-coated beads (25 µl per 1 × 10⁶ cells) for 10 min, 30 min, 1 h, or 2 h at 37°C; beads were then removed by placing the suspension on a magnet for 2 min, and cells in the supernatant were pelleted and resuspended in 200 µl media (see Supplementary Materials for bead constitution). Resting and activated cells were stained live with primary monoclonal or polyclonal antibodies against surface receptors of interest (5 µg ml⁻¹ in media) for 30 min on ice, washed once with sterile PBS-EDTA, and fixed in 4% paraformaldehyde (PFA) and 0.01% glutaraldehyde for 30 min on ice. After three PBS washes, cells were resuspended in 200 µl of 1% BSA, stained with secondary antibodies (2 µg ml⁻¹) for 1 h at room temperature (RT), and washed twice with PBS.

For T cell:tumor cell conjugates, OT-I T cells were first stained live with Armenian hamster anti-mouse TCR (clone H57-597, 5 µg ml⁻¹) for 30 min on ice, washed once with sterile PBS-EDTA, then mixed with MC38-OVA cells at a 1:1 ratio and centrifuged at low speed to initiate conjugation. Conjugates were then incubated at 37°C for 2, 5, or 10 min. After conjugation, samples were plated on poly-D-lysine–coated coverslips and fixed in 4% PFA and 0.01% glutaraldehyde for 15 min at RT. After thorough washing, they were stained with rat anti-mouse CD8 (clone 53-5.8, 5 µg ml⁻¹ in 1% BSA) for 1 h at RT, then with secondary antibodies (2 µg ml⁻¹ in 1% BSA) for 1 h at RT. For samples stimulated with beads and T cell:tumor cell conjugates, all time points per experiment were done in parallel.

For gelation, samples were sealed in a chamber formed by two #1 coverglass spacers on an inverted glass slide. Suspension cells were resuspended in gelation solution (see Supplementary Materials) and covered with a #1 coverglass. For conjugates, gelation solution was pipetted between the spacers and the cell-bearing coverslip was placed cell-side down. Gels were polymerized under UV light (365 nm) for 6 min, cut into pieces, and homogenized in buffer (8 M urea, 100 mM glycine, 0.5 M Tris, 25 mM EDTA, 2× PBS in dH₂O, pH 8.4) for 1 h at 70°C. They were then washed three times for about 30 min each in 0.1% C12E10 in 1× PBS at RT. For post-expansion staining, gels were incubated with primary antibodies (5 µg ml⁻¹) in 0.2% Tween-20 in 5× SSCT overnight at RT, washed three times in 1× PBS (≥10 min each), and incubated with secondary antibodies (2 µg ml⁻¹) in the same buffer for 2 h at RT. After three PBS washes, gels were stained for 20 min at RT with either WGA cell-surface dye (5 µg ml⁻¹ in 1× PBS) or NHS-ester pan-protein label (5 µg ml⁻¹ in 0.2% Tween-20 in 2× SSCT), then washed in PBS for ≥30 min. Gels were imaged either in PBS (4.3× expansion) or in 1:50 PBS:dH₂O for full expansion (7.3×) after washing at least 3 times for 10 min each in PBS or 1:50 PBS: dH₂O, respectively.

Expanded gels were placed in glass-bottom 6-well imaging plates and secured with plastic wrap to prevent drift.

Images were acquired on a Nikon Eclipse Ti2 epifluorescence microscope equipped with a CSU-W1 spinning-disk confocal module and a Hamamatsu ORCA-Fusion sCMOS camera (C14440-20UP), controlled by NIS-Elements AR v.5.21.03. Channels were acquired sequentially. The CSU-W1 was operated with the 50-µm pinhole disk at 4,000 rpm. Z-stacks were acquired with 0.4-µm (40×) or 0.3-µm (60×) steps, and the pixel size at the sample was 162.5 nm (40×) or 108.4 nm (60×), corresponding to ∼38 nm and ∼25 nm in biological units at 4.3× expansion. Objectives used include: CFI Plan Apo Lambda 4× (0.2 NA), CFI Plan Apo Lambda 10× (0.45 NA), CFI Apo LWD Lambda S 40× WI (1.15 NA), and CFI Plan Apochromat VC 60×A WI (1.2 NA). The 405- , 488-, 561-, and 640-nm laser lines were used to excite DAPI, 488-, 550/555-, and 633/647-labeled samples, respectively. Each laser had a separate emission filter: 450/50 for 405 nm, 525/40 for 488 nm, 607/36 for 561 nm, and 685/40 for 640 nm.

### Lattice SIM sample preparation and imaging

For live antigen surveillance imaging, 5 × 10^6^ OT-I T cells were isolated by Ficoll-Paque centrifugation, washed, and resuspended in 200 µl media. Cells were stained with directly conjugated primary antibodies (5 µg ml^−1^) on ice for 30 min. For TCR staining, Armenian hamster anti-mouse TCRβ (clone H57-597) conjugated to Alexa Fluor 594 was used. For CD8 staining, rat anti-mouse CD8α (clone 53-6.7) conjugated to Alexa Fluor 488 was used. For CD62L staining, rat anti-mouse CD62L (clone MEL-14) conjugated to Alexa Fluor 647 was used. BMDCs were washed and plated on fibronectin-coated coverslips 15 min before imaging. OT-I T cells were then added to coverslips containing BMDCs and allowed to settle for 1 min before image acquisition.

BMDCs were not pulsed with OVA peptide for these experiments, enabling visualization of antigen surveillance behavior in the absence of cognate antigen.

Three-dimensional timelapse images were acquired on a Zeiss Lattice SIM5 microscope equipped with a Plan-Apochromat 63x (1.40 NA) DIC M27 objective and dual Hamamatsu ORCA Fusion BT cameras connected by Duolink, 488 nm, 594 nm, and 647 nm laser lines, and dual-band filters (BP 420-480 nm, LP 655 nm) controlled by ZEN Blue software. One 3D z-stack was acquired every 3.66 s (∼153 ms per z-slice), capturing approximately one-half to three-quarters of the total cell volume to maximize acquisition speed. Phase images were processed to SIM images using the ZEN Blue SIM² algorithm with default settings. Channels were aligned using ZEN Blue and a daily reference image of 0.2 µm TetraSpeck fluorescent beads (Thermo Fisher, T7280) acquired under identical settings.

### Supported lipid bilayer preparation

Phospholipid mixtures were prepared in chloroform comprising 96.5% POPC (Avanti Polar Lipids, 850457), 2% DGS-NTA(Ni) (Avanti Polar Lipids, 790404), 1% biotinyl-cap-PE (Avanti Polar Lipids, 870273), and 0.5% PEG^5,000^-PE (Avanti Polar Lipids, 880230). Lipids were combined in a round-bottom flask, dried under a stream of dry nitrogen, and further dried overnight under vacuum. The lipid film was rehydrated in PBS to a final total lipid concentration of 4 mM and incubated for 1 h to form crude liposomes. Small unilamellar vesicles were produced by extrusion through 100-nm Track-Etch membranes (Whatman) using a LiposoFast extruder (Avestin).

Eight-well Nunc Lab-Tek II chambered cover glasses were cleaned by immersion in 5% Hellmanex at 55°C overnight, rinsed extensively with 18 MΩ water, and treated twice with 3 M NaOH at 55°C for 15 min with extensive rinsing between treatments. Chambers were dried under compressed air. To form the bilayer, 0.25 ml of 0.4 mM liposome solution was added per well and incubated for 30 min, then rinsed with 8 ml 1× PBS by repeated addition and aspiration of 0.5 ml aliquots. Bilayers were blocked with 2% BSA in PBS for 30 min, then incubated with unlabeled streptavidin (25 ng per well) for 30 min followed by 1× PBS rinsing. Protein mixtures containing ICAM-1 (63 ng) and biotinylated H-2K^b^–OVA^257–264^ (SIINFEKL) monomer (6 ng; provided by the NIH Tetramer Facility) in 2% BSA were added per well and incubated for 30 min. Wells were then rinsed with 1× PBS. After rinsing, Qdot–streptavidin (25 ng per well) was added for 30 min. Bilayers were rinsed and equilibrated in imaging medium (phenol red-free RPMI supplemented with 2% FBS, 100 U ml^−1^ penicillin, 0.1 mg ml^−1^ streptomycin, 2 mM L-glutamine, 10 mM HEPES, and 50 µM β-mercaptoethanol) and warmed to 37°C before use. For low-density pMHC experiments, the pMHC concentration was reduced tenfold while all other preparation steps were performed identically.

### TIRF-SCM sample preparation and imaging

Live OT-I and C57BL/6 CD8^+^ T cells were isolated by Ficoll-Paque centrifugation then labeled on ice with TCR (clone H57-597) and one of two CD8 antibodies: a non-blocking CD8α (clone 53-6.7) or a blocking CD8β (clone 53-5.8) that disrupts CD8–pMHC binding. During imaging, ∼2-3 × 10^4^ labeled T cells were deposited onto supported lipid bilayers (SLBs).

Images were acquired on a custom-built spinning-disk confocal microscope equipped with a Nikon 100×/1.49 NA TIRF objective, an Andor iXon X3 DU897 EMCCD camera, and a Nikon TIRF dichroic (C140078; 405/488/561/635). Image acquisition was controlled using Andor iQ 3.5 software. Channels were collected sequentially at each time point. Time-lapse series were acquired at 200 ms intervals or 2 s intervals at 37°C in imaging medium. The 405-, 488-, and 641/647-nm laser lines were used to excite quantum dots (QD), CD8-AF/CF488, and TCR-AF647-labeled samples, respectively. Laser line selection and intensity modulation were controlled by an acousto-optic tunable filter associated with an Andor ALC laser combiner.

### NanoMAP image processing

Raw ND2 files were converted to IMS format for analysis in Imaris, and voxel dimensions were divided by the expansion factor to restore biological scale. Individual cells were cropped and background subtracted. The cell boundary was defined by an Imaris Surface created from the WGA channel, from which a 3D distance transformation (DT) channel was computed (negative values inside and positive values outside the cell). Voxels with DT values of −0.2 to 2 µm defined the cell region, and voxels with DT values of 0.15 to 2 µm defined the microvillar region, which excludes cell body signal; voxels outside each region were set to zero. Receptor clusters were segmented as Imaris Surfaces from the masked cell-region receptor channels, and microvilli from the masked microvillar-region WGA channel; residual objects inside or outside the cell were removed manually. In T cell:tumor cell conjugates, receptor clusters were segmented across the whole cell and classified as synaptic if they touched the synaptic contact zone based on the WGA staining of the T cell and tumor cell. Microvilli were also only segmented from the non-synaptic cell region based on the synaptic contact zone.

### Microvillar enrichment analysis

Microvillar receptor enrichment was quantified using a custom Python script (MV Enrichment Analysis) adapted from a previously described spherical coordinate profiling method (*9*). For each cell, z-stack TIFF images were exported from processed Imaris files comprising the membrane (WGA), receptor, and “Distance to Cell” channels. The “Distance to Cell” channel was generated by applying the Imaris distance transformation function to the segmented surface of the 3D cell body (excluding microvilli). The Python script extracted z-slices from the mid-section of the cell where microvilli were clearly resolved within the xy plane. To capture microvilli spanning multiple focal planes, each fluorescence channel was averaged across 3 consecutive z-slices. For each averaged slice at a given z, the corresponding “Distance to Cell” channel was used as a signed distance reference map that assigns each pixel a radial distance *r* from the cell boundary (*r* < 0 inside the cell, *r* = 0 at the boundary, and *r* > 0 outside the cell) (**fig. S2D**).

All channels were next transformed into polar coordinates centered on the cell centroid. Fluorescence intensity was sampled along rays emanating from the centroid and averaged within small radial bins of *r*, yielding fluorescence intensity as a function of angular position *θ* and *r* from just inside the cell boundary to 1.2*μ*m beyond it (**fig. S2E**). The angular step size was set such that the arc length at the cell boundary approximated the width of a single microvillus. Each profile was min–max normalized for peak detection, whereas raw intensities were used for all quantitative measurements. For each channel and slice, the background level *b* was taken as the mode of the raw intensity histogram, and the noise *σ* was estimated from values below the mode. Background *b* was subtracted from all intensities prior to quantification, and *b* + 3*σ* set the minimum threshold for peak detection.

Both the total membrane region and the microvillar region were defined from the WGA reference channel so that every receptor channel was measured across identical spatial masks (**fig. S2E**, masked intensity panels). Within each angular bin, peaks in WGA intensity were detected along *r*, and the corresponding region of that bin spanned from the half-prominence bound of the innermost peak to that of the outermost peak. The total membrane region, including both microvilli and the cell-body plasma membrane, was defined using a detection threshold between the 80^th^ and 85^th^ percentile of the slice’s normalized WGA intensity values. The microvillar region was defined via a second, more stringent pass between the 85^th^ and 90^th^ percentile. In this pass, each angular bin was classified by the radial position of its peak center *c*, with angular bins satisfying *c* ≥ 0.03 *μm* assigned to microvilli (**fig. S2E**, membrane intensity panel). The WGA peak spans of these microvillar bins collectively formed the microvillar region (**fig. S2E**, masked membrane intensity in magenta). In both passes, the detection threshold was constrained to remain at or above the background floor *b* + 3*σ*. The detected membrane and microvillus regions were inspected visually in every z-slice against the WGA image (**fig. S2E**, bottom panels), and the percentile thresholds were adjusted per cell until the detected membrane and microvillar regions matched those in the WGA channel.

For each fluorescent channel (receptors and WGA), background-subtracted intensity was summed over the total membrane region to give *I_total_* and over the microvillar region to give *I_MV_*. The fraction of each receptor on microvilli in a given slice was calculated as *R_MV_* = *I_MV_*/*I_total_*. To normalize for total membrane surface area within microvilli, the *R_MV_* of each receptor was compared against that of WGA in the same slice: 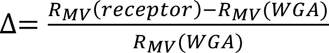, where Δ > 0 indicates receptor enrichment in microvilli relative to the bulk plasma membrane (**fig. S2F**). Values of Δ were averaged across z-slices for each cell and reported as mean±SEM (**fig. S2G**).

### Receptor colocalization and microvillar distribution

Receptor–receptor and receptor–microvillus colocalization was quantified by binary voxel overlap. Segmented objects were converted to binary masks, and colocalization was expressed as the fraction of voxels of the receptor of interest (or of microvilli) that overlapped with the second receptor (or with microvilli). To assign receptor clusters to individual microvilli, two custom Imaris XTensions were used: Surface Index Mask, which labels each voxel of a segmented object with the object’s unique ID, and Nearby Surfaces, which reports for each microvillus all CD8 and TCR clusters within 0.3 µm, with their IDs, volumes, and shortest distances to the microvillus. Clusters were counted as microvillar only if they overlapped the microvillus, and clusters contacting several microvilli were assigned to a single microvillus to avoid double counting. All receptor clusters were then categorized as microvillar or cell body, and the microvillar fraction was calculated as the sum of microvillar clusters divided by the sum over all clusters (microvillar plus cell body) for cluster number, intensity, and volume.

For T cell:tumor cell conjugates, non-synaptic microvillar density was calculated as the number of non-synaptic microvilli divided by the estimated non-synaptic T cell surface area. The T cell was approximated as a sphere with radius R derived from its segmented volume V, R = (3V/4π)^1/3, giving a whole-cell surface area of SA_cell = 4πR². The synaptic contact zone was approximated as a circle with diameter d, measured as the maximum width of the T cell–tumor cell contact zone in the z-slice through its center, giving SA_syn = π(d/2)². The non-synaptic surface area was calculated as SA_nonsyn = SA_cell − SA_syn.

### Intra-microvillar receptor positioning

Within CD8⁺TCR⁺ microvilli, a distance ratio was calculated for each receptor cluster as its maximum distance from the cell body divided by the height (distance from the tip to the cell body) of the microvillus; values ≥1 indicate tip localization and values <1 indicate shaft localization. To compare the relative positions of CD8 and TCR, a CD8:TCR distance ratio was calculated as the maximum distance of the most distal CD8 cluster divided by that of the most distal TCR cluster in the same microvillus (>1, CD8 higher; <1, TCR higher; 1, equal). To summarize the relative tip preference of CD8 versus TCR in each cell across all microvilli, a cell score *S* was calculated across all microvilli of the cell as

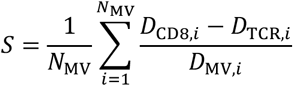

where *N*_MV_ is the total number of microvilli, *D*_MV_ is the length of microvillus *i*, and *D*_CD8_ and *D*_TCR_ are the maximum distances of its most distal CD8 and TCR clusters from the cell body, set to 0 when that receptor is absent. Positive scores indicate a CD8 preference for microvillar tips, negative scores a TCR preference, and scores near zero no preference.

### TIRF-SCM image processing and tracking

Drift was corrected in each channel with the ImageJ plugin Fast4DReg, and the TCR and QD channels were manually aligned to the CD8 channel. For TIRF-SCM movies acquired at 5 frames per second, the cell contact area was defined by an Imaris Surface created from CD8 fluorescence and expanded by 0.15 µm with a custom XTension (Contact Segmentation) to produce a cell mask. Within this mask, MV footprints were identified as local intensity minima in the QD channel, delineated by seeded region growing (3 iterations; minimum contact size, 4; intensity cutoff, 2; Gaussian filter σ = 0.83 with kernel size 6; Gaussian blur σ = 1; no smoothing), segmented as Imaris Surfaces, and tracked by autoregressive motion tracking (maximum displacement, 0.4 µm; maximum gap, 3 frames). Footprint tracks lasting ≥2 frames were retained. CD8 and TCR clusters were detected as 0.4-µm Imaris Spots, using region growing based on local fluorescence contrast and tracked by autoregressive motion tracking (maximum displacement 0.4, maximum gap 3 frames, minimum track length 4). Tracking was restricted to early recognition events from the start of footprint generation to shortly after maximum cell spreading (0-50 s). Binary masks generated from the tracked footprints and spots were used for subsequent analysis.

### Footprint receptor occupancy and acquisition

At each frame (0.2 s), each footprint (identified from the Contact Segmentation XTension) was classified by whether CD8 and TCR mask signal was present within it as receptor-free (FP only), CD8 only (FP+CD8), TCR only (FP+TCR), or both (FP+CD8+TCR). The birth of each footprint was defined as the first frame of a run of footprint signal lasting ≥0.8 s (to exclude transient detections), after bridging dropouts of up to 3 frames within the track; tracks without such a sustained run were excluded from all birth-based analyses. The receptor state at the birth frame was recorded as the footprint’s state at onset as one of the four states described above. All footprints with a sustained run were followed from birth until the end of their track, and the fraction of footprints that ever became CD8⁺TCR⁺ by the end of their track was calculated for all footprints and for each birth state. To determine the order of receptor recruitment, newly formed footprints with no receptor signal at onset were classified by the first receptor acquired: CD8 alone (FP→CD8), TCR alone (FP→TCR), or both simultaneously (FP→CD8+TCR). Footprints that first acquired a single receptor were followed further to identify the first frame at which the other receptor was also present (FP+CD8→TCR or FP+TCR→CD8). Acquisition times were measured from the birth frame.

To quantify how quickly receptor-free footprints acquired receptor, the percentage of newly formed, receptor-free footprints that were still present (track not yet ended) and the percentage that were still present and receptor-free were calculated at each frame after birth, both relative to the total number of newly formed receptor-free footprints. A footprint left the receptor-free population when it acquired CD8 and/or TCR or when its track ended, including at the end of imaging. The still-receptor-free curve was fit over the full time window with a single exponential decay, y(t) = 100·e^(−kt), constrained to 100% at t = 0, by nonlinear least squares, and the half-life was calculated as ln2/k. The 95% confidence interval of the half-life was obtained by bootstrapping: footprints were resampled with replacement (1000 iterations), the curve was rebuilt, and the fit was repeated, and the 2.5th and 97.5th percentiles of the resulting half-lives were reported. Goodness of fit was assessed by R².

### Cell contact region intensity ratio and T cell behavior

The cell contact region was defined as an Imaris Surface generated from CD8 fluorescence, and the surrounding non-contact region was defined from the distance transformation of this surface. The ratio of mean QD fluorescence in the cell contact region to that in the non-contact region was calculated at each time point; values <1 indicate quantum dot exclusion by close membrane contact, and values ≥1 indicate absent or transient contact.

T cell behavior on the SLB was classified from whole-cell, 2 s interval movies into seven categories based on CD8 and TCR microcluster dynamics and cell movement: full activation (centripetal TCR microcluster migration to a cSMAC with strong spreading), weak activation (reduced cSMAC formation and spreading), attachment (spreading without cSMAC formation), crawling (movement with a leading edge and uropod while maintaining contact), tip-scanning (stable microvillar probing without spreading), tip-hopping (brief, unstable microvillar contacts), and flying (no sustained contact). Each cell was assigned to one category, and the percentage of cells in each category was calculated per condition.

### CD8–TCR paired-track analysis

For TIRF-SCM movies acquired at 0.5 frames per second, CD8 and TCR clusters were detected as 0.4-µm fixed-size Imaris Spots and tracked by autoregressive motion tracking (maximum displacement 0.53 µm, maximum gap 1 frame, minimum track length 2 frames). Because analysis was focused on early recognition events prior to cSMAC formation, CD8 and TCR tracks were truncated at a cell-specific end frame. For CD8^✓^TCR^✓^, tracks were kept up to maximum cell spreading; for CD8^✗^TCR^✓^, tracks were kept up to the start of TCR retrograde flow to the cSMAC given that cell spreading was inhibited in this condition. Tracks with fewer than 5 detected frames (10 s) were excluded. A CD8 or TCR spot was scored as paired in a frame when it overlapped the partner receptor’s binary mask (voxel overlap > 0). A pairing event was defined as ≥3 consecutive paired detections (≥6 s) within a track; frames bridged by Imaris gap closing did not interrupt an event, whereas an unpaired detection ended it. Tracks with at least one pairing event were classified as paired, and all other tracks as never paired.

FP intensity (based on QD fluorescence) was normalized to the mean non-contact cell region intensity of each cell, (F – F_non-contact_)/F_non-contact_, so that negative values indicate QD exclusion (close contact). F_non-contact_ was calculated specifically over the timeframe that CD8 and TCR tracks were present, which varied by cell. Paired tracks were aligned to the first frame of their first pairing event (t = 0) and divided into two subsets: (1) start-at-pairing tracks, whose first detected frame was the first frame of the first pairing event, and (2) pre-pairing tracks, which were detected before pairing. For each cell and receptor, the percentage of tracks that were paired or never paired, and the percentage of paired tracks that started at pairing or were pre-pairing, were calculated.

Normalized FP intensity was averaged per track in 5-s bins, then across tracks within each cell. For the start-at-pairing and pre-pairing pools, a cell’s bin was retained only if both TCR and CD8 had ≥10 tracks in that bin; curves are shown as mean ± SEM across cells for bins retained in ≥3 cells. For pre-pairing tracks, ΔFP was calculated per track as the mean normalized FP intensity after pairing (3 to 60 s) minus that before pairing (−60 to −3 s), requiring ≥2 time points in each window. Negative values indicate deepening of contact at pairing and values near zero indicate transient or absent contact. The median ΔFP was calculated per cell.

### Image presentation

ExM, lattice SIM, and TIRF-SCM images were processed and rendered in Imaris 10.0. Brightness and contrast were adjusted linearly and matched across all images within a figure panel and across conditions being compared. ExM images for bead-stimulation and conjugate experiments were acquired under the same settings across time points for comparison. ExM images are shown after background subtraction and masking of intracellular and extracellular signal (**fig. S1E**), and all ExM analyses were performed on these processed images. All ExM image scale bars have been adjusted to biological scale other than in fig. S1B. Lattice SIM images were reconstructed with the ZEN SIM² algorithm using default settings. TIRF-SCM images were drift-corrected with Fast4DReg in Fiji 4, and the TCR and QD channels were manually aligned to the CD8 channel. QD fluorescence is displayed with an orange lookup table so that MV footprints appear as dark regions. All TIRF-SCM analyses were performed on the drift-corrected, channel-aligned data without further processing. No deconvolution, denoising, frame averaging, or smoothing was applied. Figures were assembled in Inkscape.

### Statistical analysis

Statistical analyses were performed using GraphPad Prism 11 or Python 3. The unit of analysis depended on the measurement. For expansion microscopy (ExM) measurements and TCR–CD8 paired track analyses, individual cells were the unit of analysis. In the paired track analyses, track-level values were first summarized within each cell (as the per-cell mean or median, or as the percentage of tracks per cell), and statistical tests were performed across cells. ΔFP distributions are shown pooled across cells for visualization but were tested using per-cell medians. Microvillus footprint (MV FP) acquisition measurements (**Fig. 6 and fig. S11**) were pooled across cells and are reported descriptively. For flow cytometry, independent experiments were the unit of analysis. Sample sizes, replicates, and the statistical tests used are indicated in the figure legends. Parametric or nonparametric tests were selected following a Shapiro-Wilk test for normality. Two-group comparisons used two-tailed Welch’s, paired, or one-sample t tests, or two-tailed Wilcoxon signed-rank tests (paired by cell, or of per-cell values versus 0). Comparisons across time points used Brown-Forsythe and Welch ANOVA with Dunnett’s T3 multiple comparisons, Kruskal-Wallis tests with Dunn’s multiple comparisons, or one-way ANOVA with Dunnett’s (versus resting) or Tukey’s (all pairs) multiple comparisons. Changes over time were assessed with planned linear trend contrasts on per-cell means. Multiple comparisons were corrected with the Bonferroni method for multiple t tests against a common reference, and with the Holm method for flow cytometry fold changes across time points and for the within-condition comparisons of the paired-track pools. Cluster volumes were log-transformed before analysis and are shown as geometric means with 95% confidence intervals. Flow cytometry MFI values were compared with same-day resting cells by ratio paired t tests (one-sample t tests of log₂ fold change versus 0). The decay of receptor-free MV FPs was fit with a single-exponential function by nonlinear least squares. Tests were considered significant at P < 0.05. Data are presented as mean ± SD, box plots (median, interquartile range, and 1.5× interquartile range whiskers), or geometric mean with 95% confidence intervals, or as mean ± SEM across cells for time series.

## Supplementary Materials

Supplementary Materials and Methods

Figs. S1 to S12

Tables S1 to S4

Captions for movies S1 to S11

## Acknowledgments

The authors thank Dr. Robert Eil (Oregon Health & Science University) for kindly providing the MC38-OVA cell line. They thank Dr. Jon Henninger for technical support and access to lattice SIM imaging. They also thank Dr. Simon C. Watkins for access to the Center for Biologic Imaging and Michael J. Calderon for technical support in Deep SIM imaging.

## Funding

Shurl and Kay Curci Foundation (EC)

National Institutes of Health grant RF1 MH129267 (YZ) National Institutes of Health grant R01 EB035890 (YZ) National Institutes of Health grant 1AY2AX000056 (YZ) National Institutes of Health grant R01 CA301488 (YZ)

R.K. Mellon Foundation (YZ) Eberly Family Professorship (YZ)

National Institutes of Health grant T32 GM133353, Interinstitutional Program in Cell and Molecular Biology (EL)

## Author contributions

Conceptualization: EL, SK, EC; Methodology: EL, SK, EC; Software: EL, AN, EC; Data curation: EL, SK, HA, RZ; Investigation: EL, SK, EC; Validation: EL, SK, HA, AK, YZ, EC; Formal analysis: EL, SK, EC; Supervision: AK, YZ, EC; Funding acquisition: EL, YZ, EC; Visualization: EL, SK, EC; Project administration: EC; Resources: SW, JH, YZ, EC; Writing – original draft: EL, EC; Writing – review & editing: EL, SK, HA, AN, MC, SW, JH, YZ, EC

## Competing interests

YZ and AK are co-founders of Magnify Biosciences, Inc. and are inventors on patents related to expansion microscopy. All other authors declare that they have no competing interests.

## Data, code and materials availability

Python code and in-house XTensions for Imaris used for data analysis in this paper are available on GitHub (https://github.com/Cai-Lab-CMU/CD8_trimeric_cooperativity). Additional data are available by request.

Generative AI (Claude Sonnet 4.6, ChatGPT-5) was used to assist in drafting and debugging code for data analysis. All AI-assisted code was critically reviewed, revised, and validated by the authors before use. The authors take full responsibility for the final analysis code, its implementation, and the reported results. During the preparation of this manuscript, generative AI (Gemini 2.5 Flash, Perplexity Sonar 2, Grammarly) was used to assist with language editing and grammar correction to improve the readability of the author-generated draft. Following the use of AI tools, the authors reviewed and revised the content as needed and take full responsibility for the accuracy, originality, and final content of the manuscript.

