## Supplementary Materials for "CD8 is constitutively enriched on T cell microvilli, facilitating adhesion and trimeric cooperativity during T cell activation"

[*]Corresponding author. Email: encai@andrew.cmu.edu


**Supporting Information Summary**

1. Supplementary Materials and Methods
2. Figs. S1 to S12
3. Tables S1 to S4
4. Captions for Movies S1 to S11

### Supplementary Materials and Methods

#### Human CD8+ T cells

CD8+ T cells were isolated from human peripheral blood mononuclear cells (PBMCs) (STEMCELL Technologies, 70025) using the EasySep Human CD8+ T cell Isolation Kit (STEMCELL Technologies, 17953). Isolated cells were then activated and expanded using ImmunoCult Human CD3/CD28 T Cell Activator (STEMCELL Technologies, 10971). Cells were cultured in ImmunoCult-XF T cell Expansion Medium (STEMCELL Technologies, 10981) with 30 U $ml^{-1}$ IL-2 and passaged every 2-3 days depending on confluency.

#### Expansion microscopy

##### *Gel synthesis*

ExM samples were prepared using the MAGNIFY protocol as described in Klimas et al. (*23*). The monomer solution was prepared with sodium acrylate (34% w/v), acrylamide (10% w/v), N,N-dimethylacrylamide (4% v/v), sodium chloride (1% w/v), N,N′-methylenebisacrylamide (0.01% w/v), 10× PBS, and $ddH_2O$. A UV initiator (2-hydroxy-4′-(2-hydroxyethoxy)-2-methylpropiophenone) was dissolved in methanol at 10% (w/v). TEMED (0.04% v/v), methacrolein (0.1% v/v), and UV initiator (1% w/v) were added sequentially to the monomer solution to prevent premature gelation.

##### *Expansion factor*

The expansion factor was determined by comparing pre- and post-ExM images of OT-I T cell nuclei stained with DAPI. The longest nuclear axis was measured in both pre- and post-expansion images, and the expansion factor was calculated as the ratio of the post-expansion to pre-expansion measurement.

#### Deep SIM sample preparation and imaging

$5 \times 10^6$ live OT-I T cells per sample were isolated by Ficoll-Paque density centrifugation, washed with media and resuspended in 200 µl media for live staining with rat anti-mouse CD8 (clone 53-6.7, Alexa Fluor 488, 4 µg $ml^{-1}$) on ice for 30 min. Cells were then fixed in 4% PFA and 0.01% glutaraldehyde on ice for 30 min, washed three times with PBS, and stained with wheat germ agglutinin (WGA, Alexa Fluor 555) for 20 min at RT. After two PBS washes, cells were resuspended in 500 µl of PBS and plated onto Cell-Tak-coated glass-bottom dishes.

Images were acquired on a Nikon Ti inverted microscope equipped with a Plan Apo 100× (1.45 NA) objective, a CrestOptics X-Light V3 spinning-disk module, and a Deep SIM scanhead with a Photometrics Kinetix sCMOS camera, controlled by NIS-Elements v.6.10.01. The 488- and 561-nm laser lines were used to excite 488- and 555-labeled samples, respectively. Each laser had a separate emission filter: 535/40 for 488 nm and 605/350 for 561 nm. SIM reconstruction was performed using the CrestOptics reconstruction algorithm.

#### pMHC-coated magnetic beads

Dynabeads M-280 Streptavidin (266 µl, Thermo Fisher) were washed and resuspended in excess PBS. Biotinylated $H\text{-}2K^b\text{–}OVA^{257–264}$ (SIINFEKL) monomer (~20 µg; NIH Tetramer Core Facility) was incubated with the beads for 30 min at RT with gentle rotation. Beads were washed 4–5 times in excess 0.1% BSA in PBS, resuspended in 2 ml of 0.1% BSA in PBS, and stored at 4°C. Beads were used within one month of preparation.

#### Flow cytometry

For each sample, $3 \times 10^6$ live OT-I T cells were isolated by Ficoll-Paque density centrifugation, washed, and resuspended in 200 µl of media. Cells were stained with primary conjugated monoclonal antibodies (4 µg $ml^{-1}$) on ice for 30 min: Armenian hamster anti-mouse TCRβ (clone H57-597), rat anti-mouse CD25 (clone PC61.5), or Armenian hamster anti-mouse CD69 (clone H1.2F3). Cells were then fixed in 4% PFA and 0.01% glutaraldehyde on ice for 30 min, washed three times with staining buffer (Invitrogen, 00-4222-57), and resuspended in 200 µl staining buffer for acquisition. Samples were acquired on a BD Accuri C6 (50,000 events in the lymphocyte gate per sample), and data were analyzed using FlowJo 10. Lymphocytes were gated on forward scatter area versus side scatter area (FSC-A vs. SSC-A), and single cells were then gated on FSC-A versus forward scatter height (FSC-H). $CD25^+CD69^+$ quadrant gates were set using unstained controls and applied identically to all samples within each experiment. Surface expression was quantified as the median fluorescence intensity (MFI) of the single-cell population, and fold change was calculated relative to same-day resting cells.

### Supplementary Figures: Figs. S1 to S12

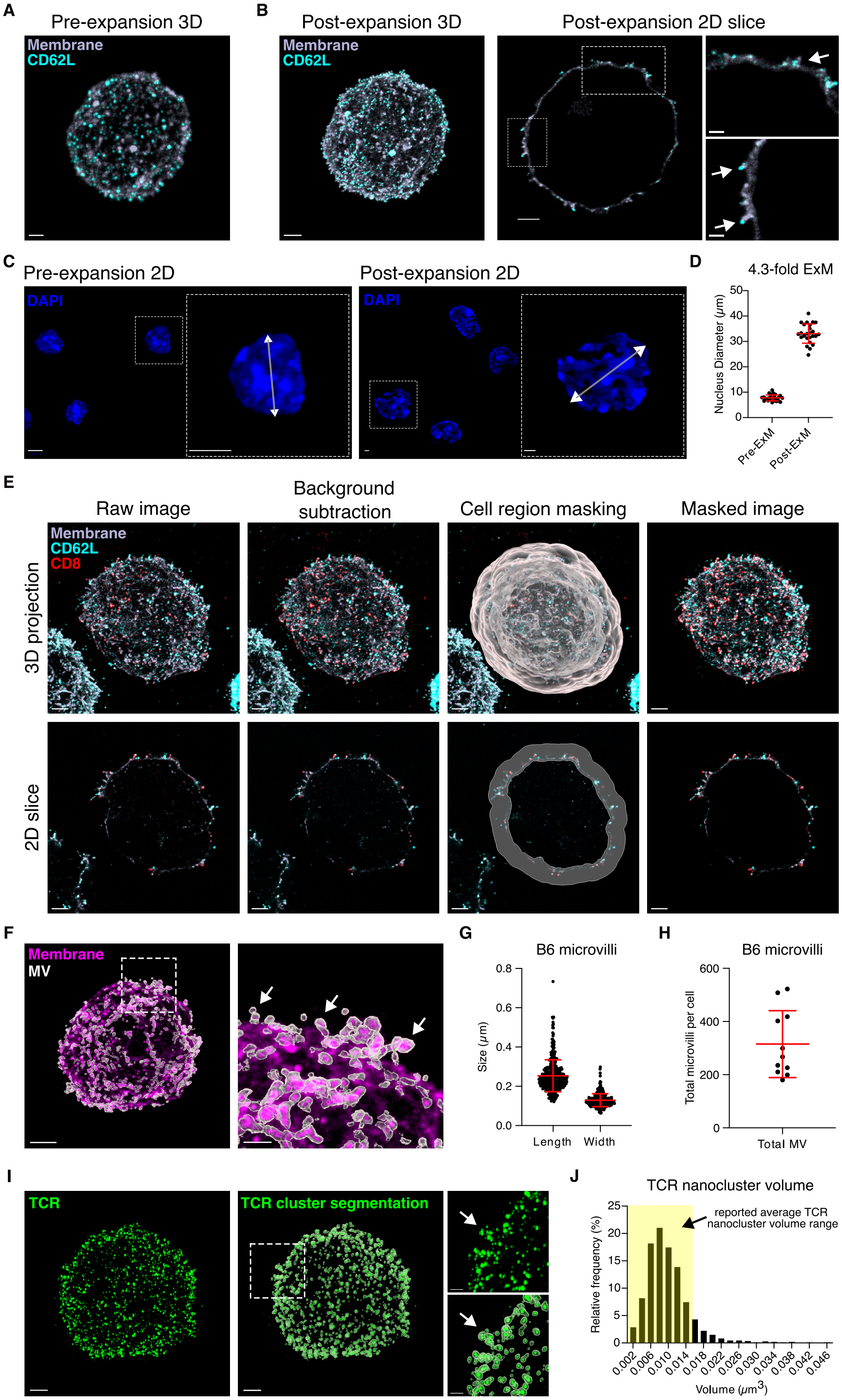



**Fig. S1. NanoMAP resolves receptor nanoclusters and membrane topology.**

**(A and B)** Pre-ExM (A) and post-ExM (B) 3D images of the same OT-I T cell stained with WGA (purple) and for CD62L (cyan), with a 2D view of the post-ExM cell; insets show membrane morphology resolved by ExM (white arrows). Scale bars, 2 µm; insets, 0.5 µm. **(C)** Pre- and post-ExM 2D images of DAPI-stained (blue) OT-I T cell nuclei; insets show measurement of the longest nuclear axis (white arrows). Scale bar, 10 µm (not corrected for expansion). **(D)** Expansion factor calculated from pre- and post-ExM nuclear diameters (mean ± SD, 4.3-fold linear expansion; $n = 25$ cells pooled from two mice). **(E)** NanoMAP processing pipeline in 3D and 2D: background subtraction and Imaris cell segmentation retain membrane fluorescence and mask intracellular and extracellular signal. Scale bar, 2 µm. **(F)** WGA staining (magenta) and microvillus segmentation (white) of an OT-I T cell; inset shows segmentation detail (white arrows). Scale bars, 2 µm; inset, 0.5 µm. **(G)** Length and width of segmented microvilli on C57BL/6 effector $CD8^+$ T cells ($n = 5$ cells from one mouse). **(H)** Number of microvilli per C57BL/6 effector $CD8^+$ T cell ($n = 11$ cells pooled from two mice). **(G and H)** Red lines, mean ± SD. **(I)** TCR staining (green) and 3D nanocluster segmentation of an OT-I T cell; insets show cluster delineation (white arrows). Scale bars, 2 µm; insets, 0.5 µm. **(J)** Distribution of TCR nanocluster volumes from the segmentation in (I) ($n = 7$ cells from one mouse). Yellow box, previously reported range of TCR nanocluster volumes, which is fully resolvable by ExM.

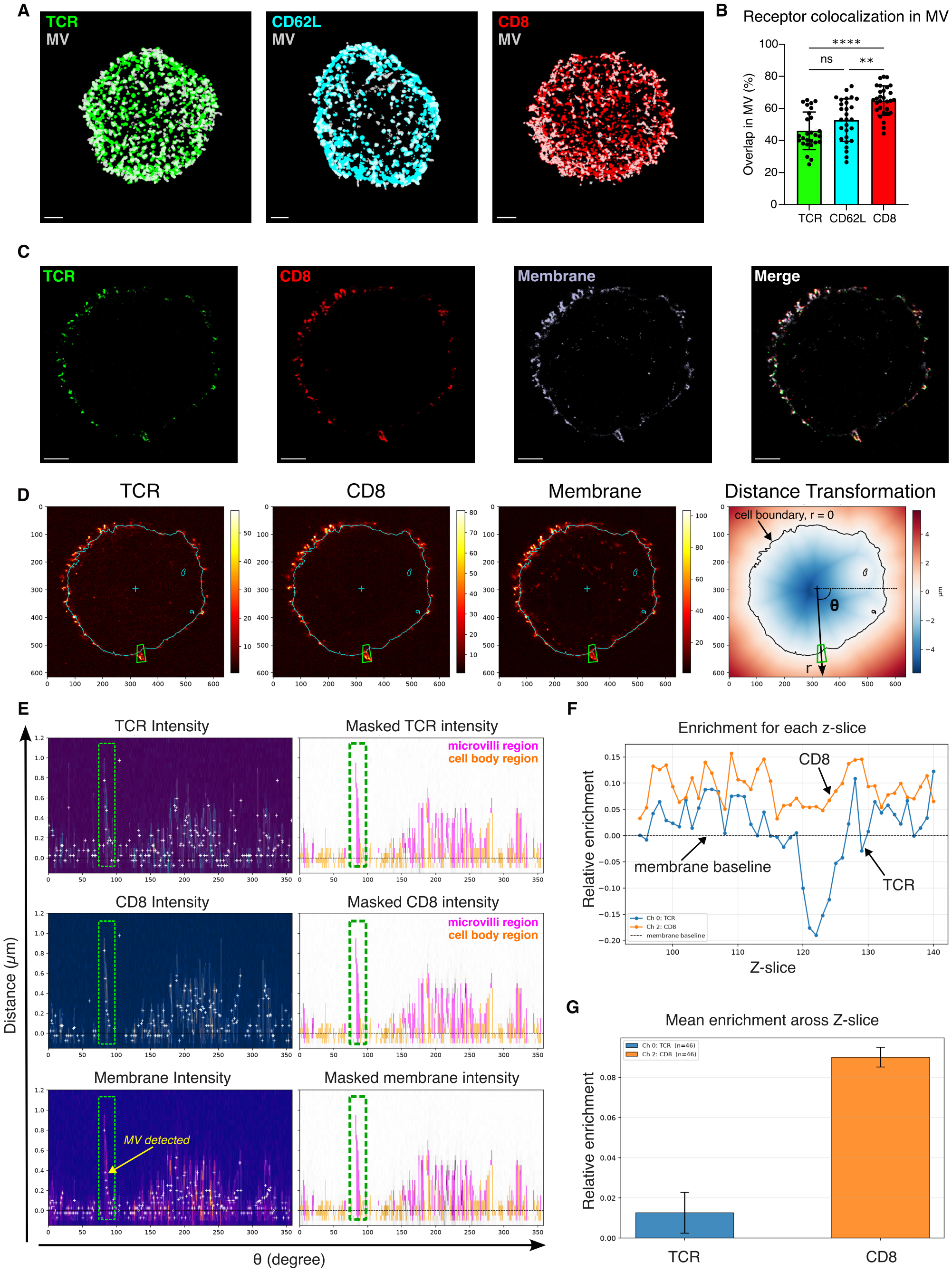


**Fig. S2. NanoMAP quantifies receptor enrichment on microvilli in 3D and 2D.**

**(A and B)** 3D occupancy. **(A)** Binary masks of segmented TCR (green), CD62L (cyan), and CD8 (red) clusters relative to microvilli (gray). Scale bar, 2 µm. **(B)** Microvillar colocalization by binary voxel overlap for TCR ($n = 27$ cells pooled from five mice), CD62L ($n = 28$ cells from three), and CD8 ($n = 31$ cells from six); bars show mean ± SD. Kruskal-Wallis test with Dunn’s multiple comparisons. **(C to G)** 2D microvillar enrichment analysis of a representative OT-I T cell. **(C)**

Mid-section 2D slice stained for TCR (green) and CD8 (red) and with WGA (membrane, purple). Scale bar, 2 µm. **(D)** TCR, CD8, and membrane intensity maps (three-slice average) with the detected cell boundary (cyan) and centroid (+), and the distance transformation map assigning each pixel a signed radial distance $r$ from the cell boundary ($r < 0$ inside, $r = 0$ at the boundary, $r > 0$ outside); $\theta$, angular position. Green box, example microvillus shown in (E). **(E)** Left, TCR, CD8, and membrane intensity as a function of $\theta$ and $r$ (0 to 1.2 µm), with detected WGA peaks (white points). Right, intensity within the WGA-defined microvillar (magenta) and cell body (orange) regions, which are applied identically to all channels. Green dashed box, the example microvillus from (D). **(F)** Relative microvillar enrichment ($\Delta$) of TCR and CD8 in each z-slice, calculated from the fraction of membrane-region intensity located in microvilli, normalized to WGA (see Materials and Methods); dashed line, membrane baseline ($\Delta = 0$). $\Delta > 0$ indicates enrichment in microvilli. **(G)** Mean $\Delta$ across z-slices for the cell in (F) ($n = 46$ z-slices); mean ± SEM. $**P < 0.01$, $****P < 0.0001$; n.s., not significant.

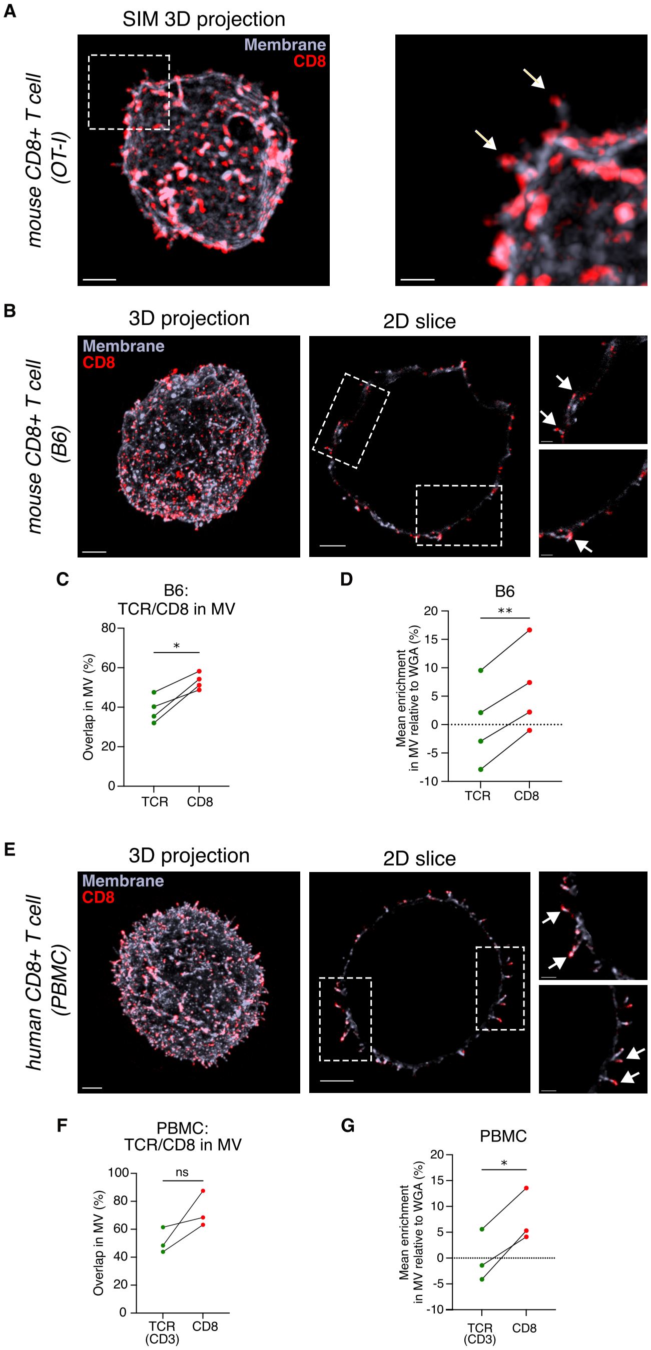


**Fig. S3. CD8 microvillar enrichment is also observed in polyclonal mouse and human $CD8^+$ T cells.**

**(A)** Deep SIM 3D image of an OT-I T cell stained for CD8 (red) and with WGA (purple); inset confirms CD8 in microvilli (white arrows). Scale bars, 2 µm; inset, 0.5 µm. **(B to D)** C57BL/6 effector $CD8^+$ T cells ($n = 4$ cells pooled from two mice). **(E to G)** Human primary effector $CD8^+$ T cells from PBMCs ($n = 3$ cells from one experiment). TCR was detected with anti-TCRβ

(C57BL/6) or anti-CD3 (human). **(B and E)** 3D and 2D ExM images stained for CD8 (red) and with WGA (blue); insets show CD8 on microvilli (white arrows). Scale bars, 2 μm; insets, 0.5 μm. **(C and F)** Microvillar colocalization by binary voxel overlap for TCR and CD8. **(D and G)** 2D microvillar enrichment of TCR and CD8 normalized to WGA. **(C, D, F, and G)** Paired *t* test. $*P < 0.05$, $**P < 0.01$; n.s., not significant.

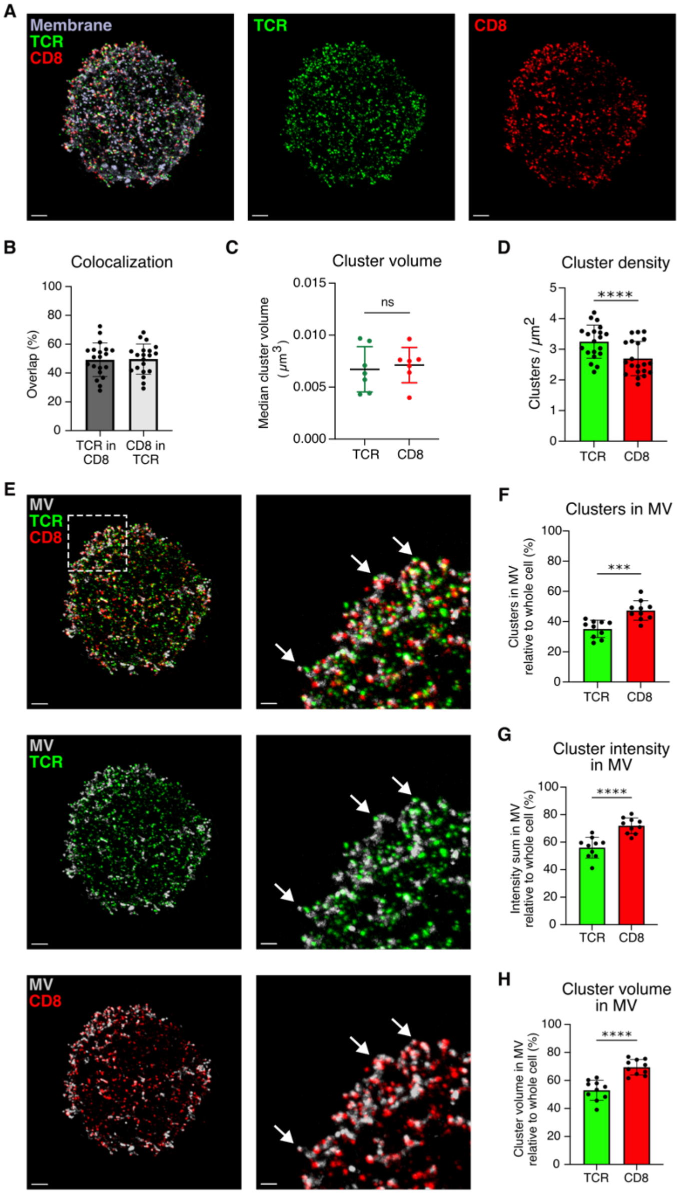


**Fig. S4. CD8 and TCR form partially distinct nanocluster pools across the cell surface.**

**(A)** 3D ExM images of an OT-I T cell stained for TCR (green) and CD8 (red) and with WGA (purple). Scale bar, 2 µm. **(B)** TCR–CD8 colocalization by binary voxel overlap ($n = 20$ cells pooled from three mice). **(C)** Median TCR and CD8 cluster volumes per cell ($n = 7$ cells from one mouse); lines, geometric mean with 95% CI. Paired $t$ test on log-transformed per-cell medians. **(D)** TCR and CD8 cluster density per cell surface area ($n = 20$ cells pooled from three mice); two-tailed Wilcoxon signed-rank test. **(E)** Image of the cell in (A) with masked WGA-labeled microvilli (gray); inset shows TCR and CD8 clusters in microvilli (white arrows). Scale bars, 2 µm; inset, 0.5 µm. **(F to H)** Percentage of TCR and CD8 cluster number (F), intensity (G), and volume (H) located in microvilli relative to the whole cell ($n = 10$ cells pooled from three mice;

resting cells are those in Fig. 3D); paired *t* test. Bars show mean ± SD. $***P < 0.001$, $****P < 0.0001$; n.s., not significant.

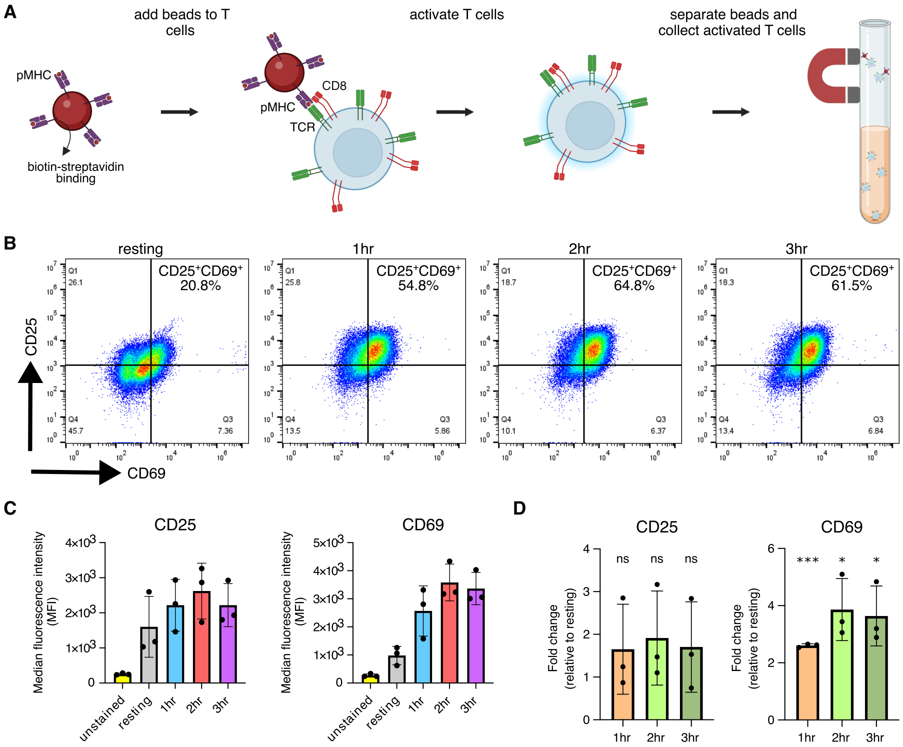


**Fig. S5. Peptide-MHC-coated magnetic beads activate OT-I T cells.**

**(A)** Schematic of the bead activation protocol used for post-activation ExM. **(B)** Flow cytometry of CD25 versus CD69 surface expression at rest and 1, 2, and 3 h after activation. Quadrant gates were set using unstained controls; the CD25$^+$CD69$^+$ population (upper right quadrant) increases over time. **(C)** CD25 and CD69 median fluorescence intensity (MFI) over activation. **(D)** Fold change for CD25 and CD69 MFI relative to same-day resting cells. Each time point was compared with resting by a ratio paired $t$ test (one-sample $t$ test of $\log_2$ fold change versus 0) with Holm correction. (**C** and **D**) $n = 3$ independent experiments; bars show mean ± SD. $*P < 0.05$, $***P < 0.001$; n.s., not significant.

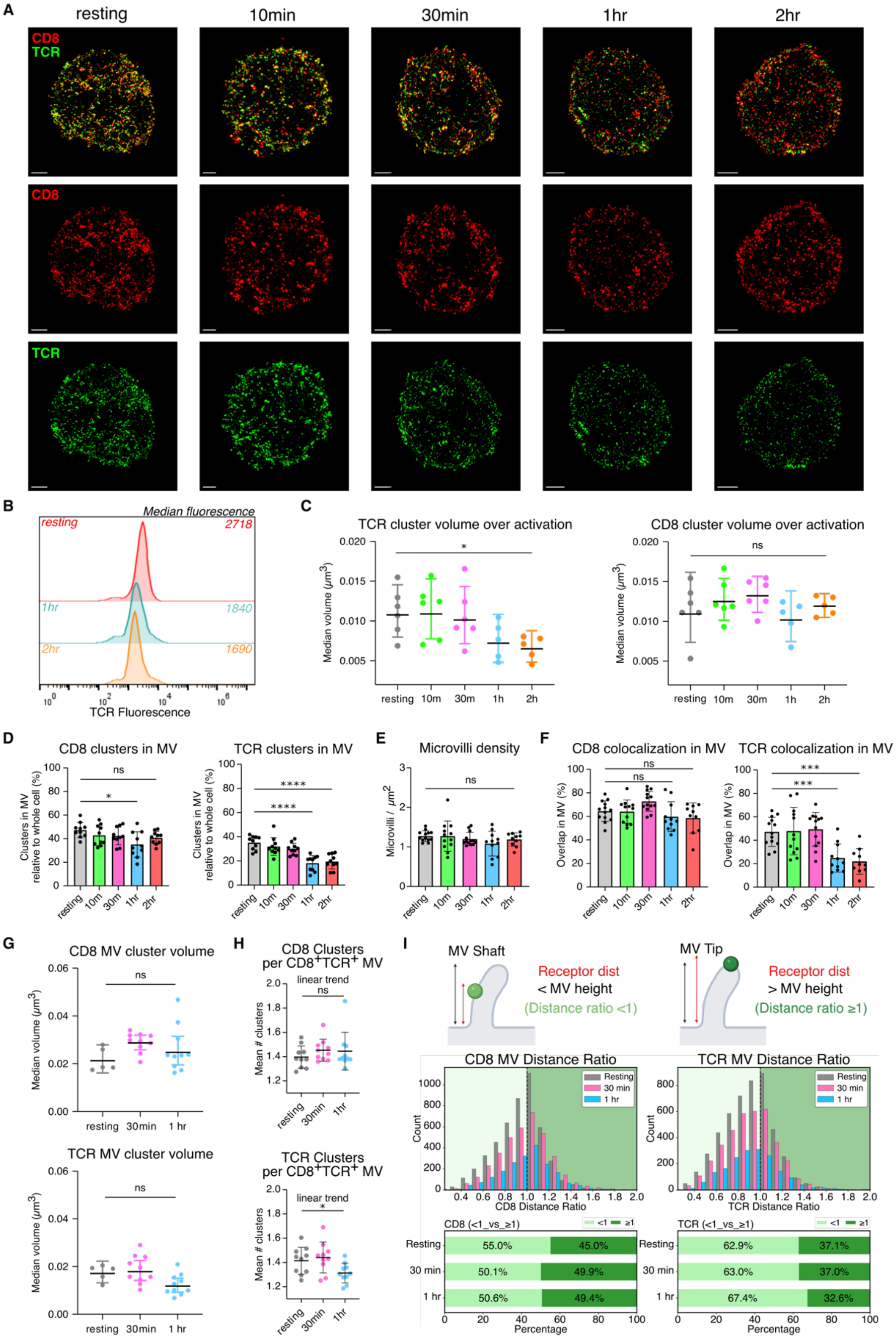


**Fig. S6. Activation depletes TCR from microvilli but not CD8.**

OT-I T cells were stimulated with pMHC-coated beads for the indicated times. **(A)** 3D ExM images of cells stained for CD8 (red) or TCR (green), acquired and displayed with identical settings. Scale bar, 2 µm. **(B)** Flow cytometry of surface TCR MFI at rest and 1 and 2 h after activation, confirming progressive TCR loss (one experiment). **(C)** Median CD8 and TCR cluster volumes per cell [$n = 6$ cells (resting, 10 min, and 30 min) and 5 cells (1 and 2 h) from one mouse]. TCR cluster volume decreased by 40% at 2 h; CD8 cluster volume did not change at any time point. **(D)** Percentage of CD8 and TCR clusters in microvilli ($n = 10$ cells per time point pooled from three mice at rest and two for activated; resting cells are those in Fig. S4F). **(E)** Microvillar density (microvilli per cell surface area). **(F)** Microvillar colocalization by binary voxel overlap for CD8 and TCR. **(E and F)** $n = 13$ (resting and 30 min), 12 (10 min), 11 (1 h), and 10 (2 h) cells; pooled from two mice. **(G)** Median volumes of microvillar CD8 and TCR clusters per cell at rest ($n = 5$ cells), 30 min, and 1 h ($n = 10$ cells each); pooled from two mice. TCR cluster volume decreased by 31% (n.s.), and CD8 cluster volume did not change. **(C and G)** Lines, geometric mean with 95% CI. **(H)** Mean number of CD8 and TCR clusters per $CD8^{+}TCR^{+}$ microvillus, per cell. **(I)** Schematic of the distance ratio ($\geq 1$, tip; $< 1$, shaft) and distribution of distance ratios for all microvillar CD8 and TCR clusters, with the mean percentage of clusters at shafts (light green) and tips (dark green) at each time point. **(H and I)** $n = 10$ cells per time point, pooled from three mice at rest and two at 30 min and 1 h; resting cells are those in Fig. 2, E and F. Bars show mean ± SD. Comparisons versus resting: Brown-Forsythe and Welch ANOVA with Dunnett’s T3 multiple comparisons (D and F); Kruskal-Wallis test with Dunn’s multiple comparisons (E); Dunnett’s multiple comparisons on log-transformed per-cell medians (C and G). Planned linear trend contrast across activation time on per-cell means (H). $*P < 0.05$, $**P < 0.01$, $***P < 0.001$, $****P < 0.0001$; n.s., not significant.

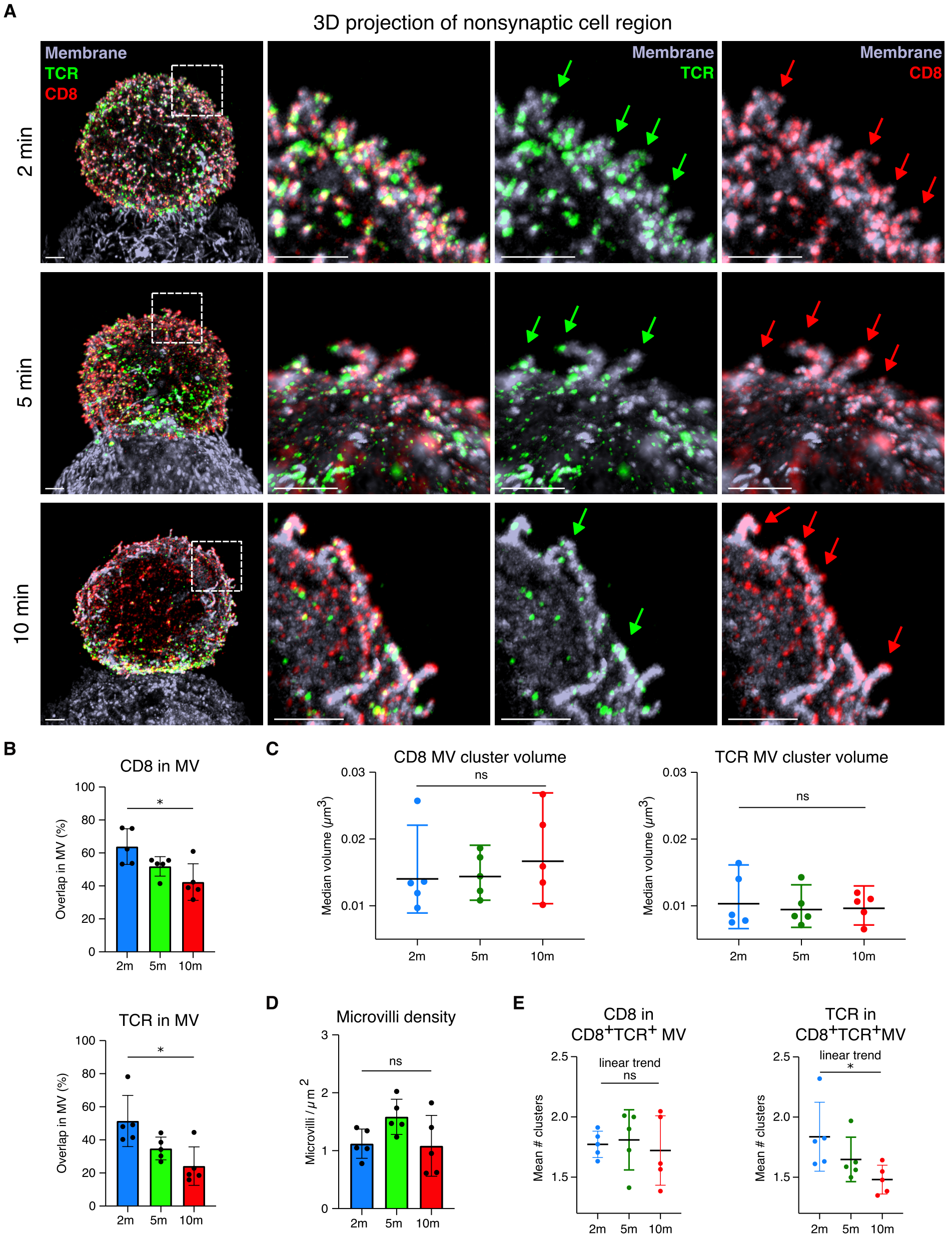


**Fig. S7. TCR declines more than CD8 in non-synaptic microvilli during synapse formation.**

**(A)** ExM images of non-synaptic regions of OT-I T cells stained for CD8 (red) and TCR (green) and with WGA (purple) 2, 5, and 10 min after conjugation with MC38-OVA cells; insets show TCR (green arrows) and CD8 (red arrows) in non-synaptic microvilli. Scale bar, 1 µm. **(B)** CD8 and TCR voxel overlap with non-synaptic microvilli. Kruskal-Wallis test with Dunn’s multiple comparisons. **(C)** Median volumes of non-synaptic microvillar CD8 and TCR clusters per cell; lines, geometric mean with 95% CI. Log-transformed per-cell medians were compared across time points by Tukey’s multiple comparisons; no comparison was significant. From 2 to 10 min, TCR cluster volume changed by −7% and CD8 cluster volume by +19%. **(D)** Microvillar density in the non-synaptic region (microvilli per estimated non-synaptic surface area). Brown-Forsythe and Welch ANOVA with Dunnett’s T3 multiple comparisons. **(E)** Mean number of CD8 and TCR clusters per $CD8^{+}TCR^{+}$ non-synaptic microvillus, per cell. Planned linear trend contrast across conjugation time on per-cell means. **(B to E)** $n = 5$ cells per time point pooled from two mice. Bars show mean ± SD. $*P < 0.05$; n.s., not significant.

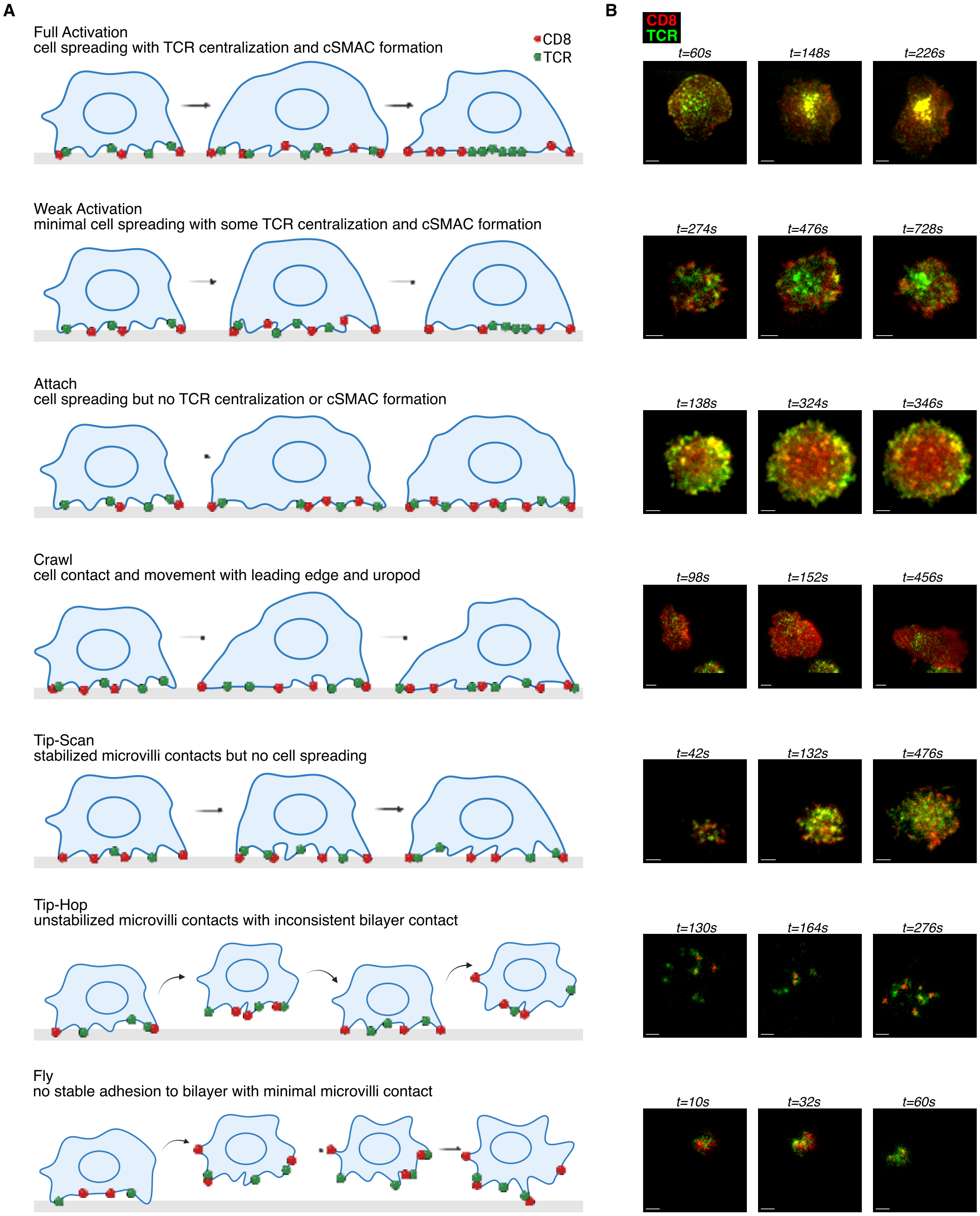


**Fig. S8. T cell behaviors on the bilayer fall into seven categories.**

**(A)** Schematic of T cell (blue) behaviors on the SLB (gray). Strong contact and activation: full activation (sustained broad contact with cSMAC formation) and weak activation (limited broad contact and diminished cSMAC formation). Stable interaction: attachment (persistent local contact), crawling (translocation with maintained contact), and tip-scanning (repeated microvillar probing with no or slow net movement). Unstable interaction: tip-hopping (brief, discontinuous MV FP formation) and flying (no sustained bilayer contact). Red and green dots, CD8 and TCR clusters. **(B)** Representative TIRF-SCM images of CD8 (red) and TCR (green) at multiple time points illustrating each behavior defined in (A). Scale bar, 2 µm.

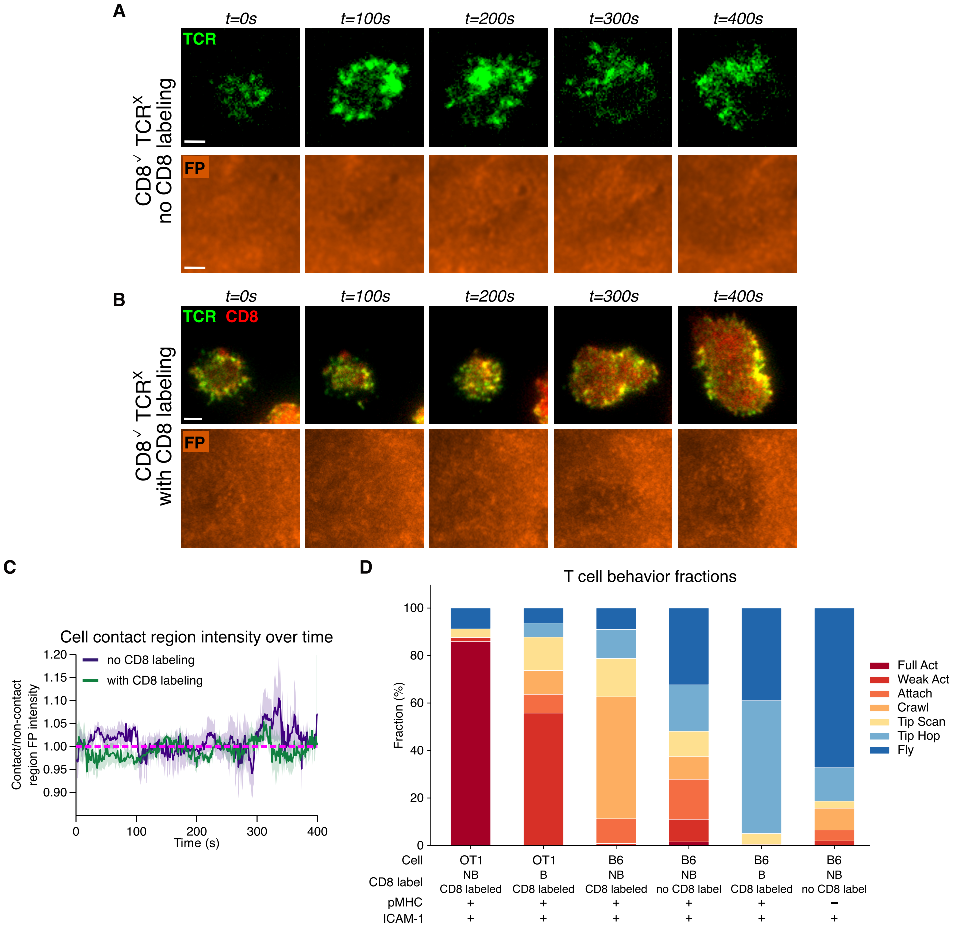


**Fig. S9. CD8-dependent bilayer adhesion occurs without antibody labeling and is further enhanced by the non-blocking anti-CD8α antibody 53-6.7.**

**(A and B)** TIRF-SCM time-lapse images of C57BL/6 T cells (CD8$^{✓}$TCR$^{✗}$) labeled for TCR only [(A), green] or for CD8 (red) and TCR (green) (B). MV FPs appear as dark regions on the orange background; the SLB presents pMHC that is not recognized by their TCR. Scale bars, 2 μm. **(C)** Cell contact region intensity (mean contact ÷ non-contact QD fluorescence) over time for cells without CD8 labeling (purple; $n$ = 4 cells from one mouse) and with CD8 labeling (green; $n$ = 6 cells pooled from two mice); mean ± SEM. (**D**) Fraction of cells showing activation (full activation, weak activation), stable interaction (attach, crawl, tip scan), or minimal interaction (tip hop, fly) under six conditions (left to right): OT-I non-blocking with CD8 labeling (n = 48 cells pooled from three mice, same as in Fig. 5F); OT-I blocking with CD8 labeling (n = 72 cells pooled from three mice, same as in Fig. 5F); B6 non-blocking with CD8 labeling (n = 92 cells pooled from three mice, same as in Fig. 5F); B6 non-blocking without CD8 labeling (n = 153 cells pooled from four mice); B6 blocking with CD8 labeling (n = 143 cells pooled from four mice, same as in Fig. 5F); and B6 non-blocking without CD8 labeling or pMHC (n = 120 cells pooled from five mice). The key below each bar indicates T cell type and the presence (+) or absence (−) of CD8 labeling, pMHC, and ICAM-1 on the SLB.

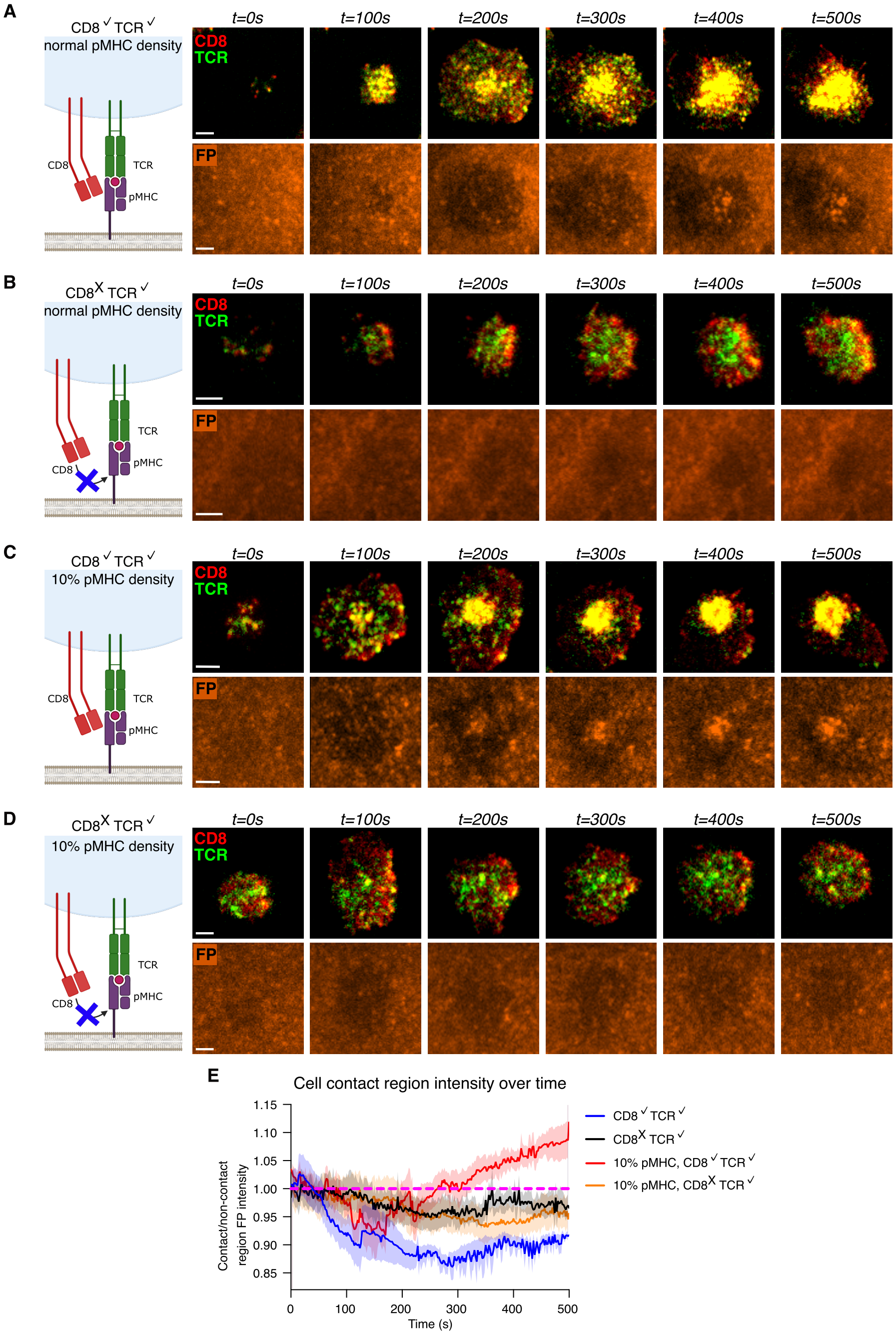


**Fig. S10. CD8 facilitates T cell activation at reduced pMHC density.**

**(A to D)** TIRF-SCM time-lapse images of OT-I T cells stained for CD8 (red) and TCR (green) under $CD8^{✓}TCR^{✓}$ (A and C) and $CD8^{✗}TCR^{✓}$ (B and D) conditions at standard (A and B) and 10% (C and D) pMHC density; MV FPs appear dark on the orange background. Scale bar, 2 µm. **(E)** Cell contact region intensity (mean contact ÷ non-contact QD fluorescence) over time for the conditions in (A) to (D); $n = 6$ cells per condition pooled from two mice (one mouse for $CD8^{✗}TCR^{✓}$ at 10% pMHC); mean ± SEM.

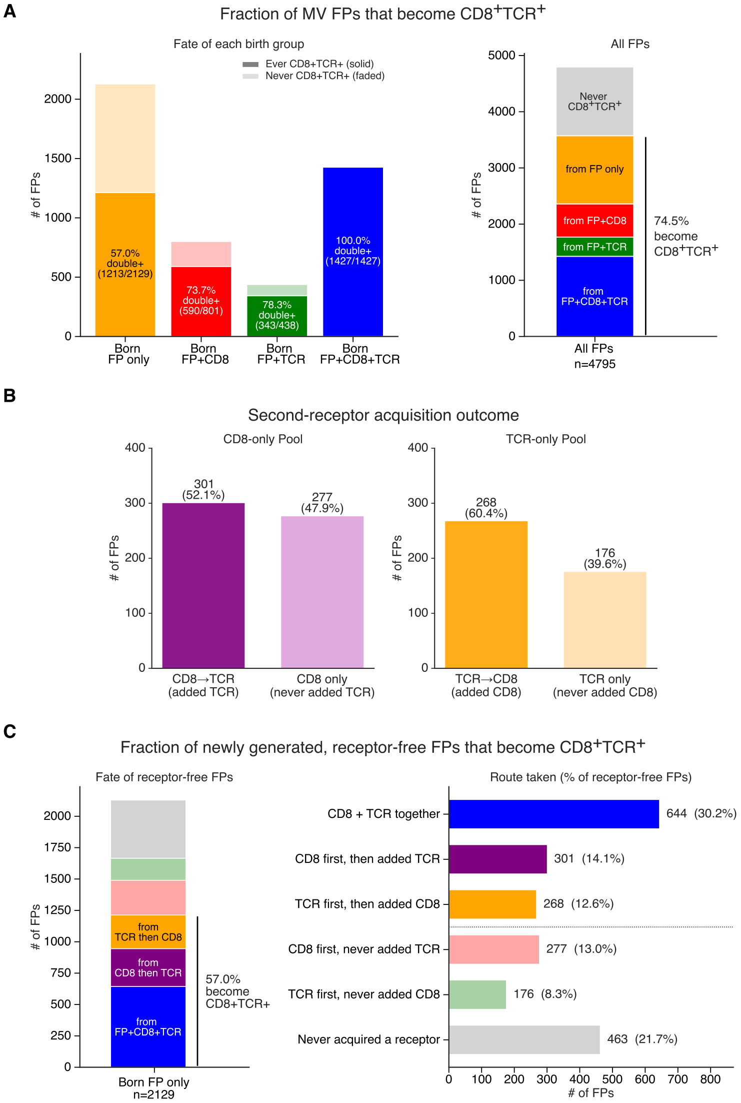


**Fig. S11. Most newly formed MV FPs acquire both CD8 and TCR.**

**(A)** Fate of all FPs ($n = 4795$) by receptor content at formation. Left, FPs formed with neither receptor ($n = 2129$), CD8 only ($n = 801$), TCR only ($n = 438$), or both ($n = 1427$); solid, FPs that became $CD8^+TCR^+$; faded, FPs that never did; percentages are of each group. Right, all FPs combined, colored by receptor content at formation as in Fig. 6C (yellow, neither; red, CD8 only; green, TCR only; blue, both): 3573 FPs (74.5%) became $CD8^+TCR^+$. **(B)** Second-receptor acquisition by newly formed FPs that lacked receptor signal at onset and acquired a single receptor first. Of FPs whose first receptor was CD8 (CD8-only pool, $n = 578$), 301 (52.1%) later gained TCR; of FPs whose first receptor was TCR (TCR-only pool, $n = 444$), 268 (60.4%) later gained CD8. FPs that acquired both receptors together are in neither pool. **(C)** Fate of the 2129 newly formed FPs lacking receptor signal at onset. Left, all FPs stacked by outcome; bracket, FPs that became $CD8^+TCR^+$ (1213 of 2129, 57.0%). Right, number of FPs following each route. Above the dotted line are the routes that led to $CD8^+TCR^+$: CD8 and TCR acquired together, CD8 first then TCR, or TCR first then CD8. Below the dotted line are FPs that acquired CD8 only, TCR only, or neither receptor for the remainder of their track. **(A to C)** FPs pooled from $n = 3$ cells from one mouse.

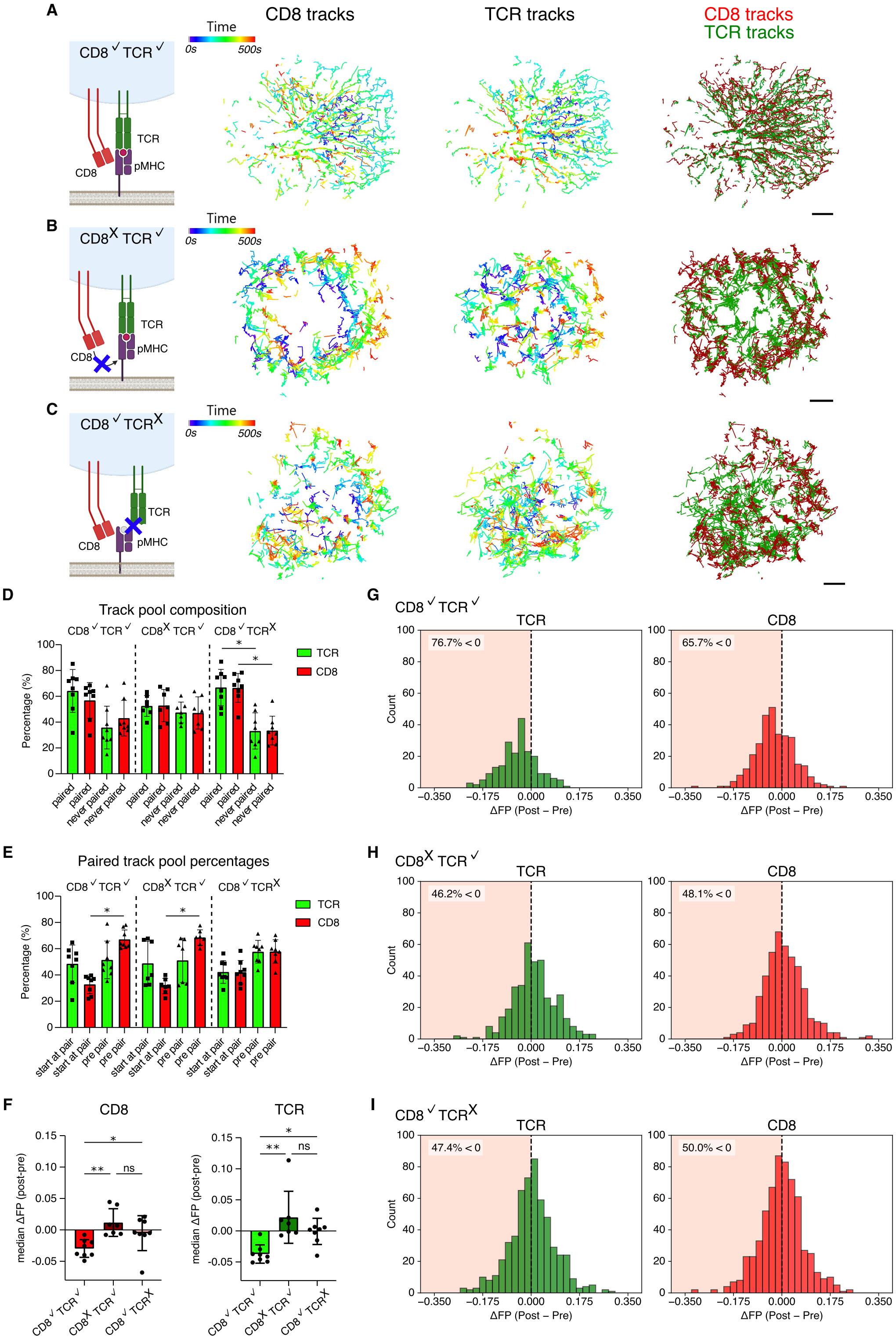


**Fig. S12. CD8-TCR pairing occurs without CD8 or TCR engagement but only co-engagement deepens microvillar contacts.**

**(A to C)** Tracks of CD8 (red) and TCR (green) microclusters across whole cells on the SLB for $CD8^{✓}TCR^{✓}$ (A), $CD8^{✗}TCR^{✓}$ (B), and $CD8^{✓}TCR^{✗}$ (C); tracks were color-coded by time, then merged and colored by receptor. Scale bar, 2 µm. **(D)** Percentage per cell of CD8 (red) and TCR (green) tracks that paired or never paired with the other receptor for ≥6 s. **(E)** Percentage per cell of paired CD8 (red) and TCR (green) tracks that were paired at track onset (start at pair) or were detected before pairing (pre-pair). **(F)** Median ΔFP per cell for CD8 and TCR. Kruskal-Wallis test with Dunn's multiple comparisons. **(G to I)** Distribution of ΔFP for pre-pairing TCR (green) and CD8 (red) tracks pooled across cells for $CD8^{✓}TCR^{✓}$ (G), $CD8^{✗}TCR^{✓}$ (H), and $CD8^{✓}TCR^{✗}$ (I); shaded region and percentage, tracks with $ΔFP < 0$. **(D and E)** Two-tailed Wilcoxon signed-rank tests paired by cell, comparing CD8 and TCR within each pool and the two pools within each receptor, with Holm correction across the three comparisons per condition; only significant comparisons are shown. Bars show mean ± SD. Sample sizes: $CD8^{✓}TCR^{✓}$, $n = 8$ cells pooled from two mice [(G) 315 CD8 and 215 TCR tracks]; $CD8^{✗}TCR^{✓}$, $n = 7$ cells pooled from two mice [(H) 453 and 383]; $CD8^{✓}TCR^{✗}$, $n = 8$ cells from one mouse [(I) 616 and 557]. *$P < 0.05$, **$P < 0.01$; n.s., not significant.

### Supplementary Tables: Tables S1 to S4

#### Table S1. Antibodies and Dyes

| Type | Name | Fluorophore | Vendor | Clone | Catalog # |
|---|---|---|---|---|---|
| Primary | Rat anti-mouse CD8α | AF488, AF647, unconjugated | BioLegend | 53-6.7 | 100723, 100724, 100702 |
| Primary | Rat anti-mouse CD8β.2 | CF488 | BioLegend | 53-5.8 | 140404 |
| Primary | Armenian hamster anti-mouse TCRβ | AF488, AF594, AF647 | BioLegend | H57-597 | 109215, 109238, 109218 |
| Primary | Chicken anti-mouse CD62L | Unconjugated | R&D Systems | — | AF576 |
| Primary | Rat anti-mouse CD62L | AF647 | BioLegend | MEL-14 | 104421 |
| Primary | Rat anti-mouse CD45 | AF488 | BioLegend | 30-F11 | 103122 |
| Primary | Rat anti-mouse CD25 | AF488 | Thermo Scientific | PC61.5 | 53-0251-82 |
| Primary | Armenian hamster anti-mouse CD69 | APC | Thermo Scientific | H1.2F3 | 17-0691-82 |
| Secondary | Donkey anti-rat | AF488 | Thermo Scientific | — | A21208 |
| Secondary | Donkey anti-rat | AF555 | Thermo Scientific | — | A48270 |
| Secondary | Donkey anti-rat | AF647 | Thermo Scientific | — | A48272 |
| Secondary | Donkey anti-rat | DyLight 650 | Invitrogen | — | SA5-10029 |
| Secondary | Goat anti-Armenian hamster | AF488 | Thermo Scientific | — | A78963 |
| Secondary | Donkey anti-goat | AF488 | Thermo Scientific | — | A32814 |
| Secondary | Donkey anti-chicken | AF555 | Thermo Scientific | — | A78949 |
| Secondary | Donkey anti-chicken | AF647 | Thermo Scientific | — | A78952 |
| Membrane dye | WGA | CF555 | Biotium | — | 29076-1 |

| | | | | | |
|---|---|---|---|---|---|
| Membrane dye | WGA | CF633 | Biotium | — | 29024-1 |
| Membrane dye | NHS ester | Cy5 | Cytiva | — | PA15101 |
| Nuclear dye | DAPI | — | Thermo Scientific | — | 62248 |

**Table S2. ExM reagents**

| Reagent | Vendor | Catalog # |
|---|---|---|
| N,N-dimethylacrylamide | Sigma Aldrich | 274135 |
| Sodium acrylate | AstaTech | H10710 |
| Acrylamide | Sigma Aldrich | A8887 |
| N,N′Methylenebisacrylamide | Sigma Aldrich | M7279 |
| Sodium chloride | Sigma Aldrich | S6191 |
| N,N,N′,N′Tetramethylethylenediamine | Sigma Aldrich | T9281 |
| Methacrolein | Sigma Aldrich | 133035 |
| 2-Hydroxy-4′-(2-hydroxyethoxy)-2-methylpropiophenone | Sigma Aldrich | 410896 |
| Urea | Sigma Aldrich | U5378 |
| Glycine | Sigma Aldrich | G8898 |
| 0.5M EDTA | VWR | BDH78301 |
| Tris base | Thermo Scientific | BP152-1 |
| Phosphate Buffered Saline, 10x Solution | Sigma Aldrich | 11666789001 |
| Ultrapure SSC, 20X | Thermo Scientific | 15557044 |
| Tween 20™, Ultrapure, Thermo Scientific™ | Thermo Scientific | J20605.AP |
| Triton™ X-100, BioXtra | Sigma Aldrich | T9284-100ML |
| 365 nm 300-W LED UV Curing Lamp | Somesino (via Amazon) | sin-002 |

**Table S3. Cell culture, sample prep, and imaging reagents**

| Reagent | Vendor | Catalog # |
|---|---|---|
| RPMI | Thermo Scientific | 11875093 |
| DMEM | Thermo Scientific | 11965092 |
| Fetal bovine serum | Thermo Scientific | A5256701 |
| Penicillin-Streptomycin-Glutamine | Thermo Scientific | 10378016 |
| HEPES-buffered saline | Thermo Scientific | J67502.AE |
| 2-Mercaptoethanol | Thermo Scientific | 21985023 |
| DPBS | Thermo Scientific | 14190250 |
| Bovine Serum Albumin | Sigma Aldrich | A4503-100G |
| Interleukin-2, human, recombinant (E. coli) | Sigma Aldrich | 11011456001 |
| Recombinant Murine IL-4 | PeproTech | 214-14 |
| Recombinant Murine GM-CSF | PeproTech | 315-03 |

| | | |
|---|---|---|
| Blasticidin S Hydrochloride Powder (50mg) | Research Products International | B12200-0.05 |
| Ficoll-Paque Plus | Cytiva | 17-1440-02 |
| Fibronectin | Sigma Aldrich | 341631-1MG |
| Easy-Sep Mouse CD8+ T Cell Isolation Kit | STEMCELL | 19853 |
| Easy-Sep Human CD8+ T Cell Isolation Kit | STEMCELL | 17953 |
| ImmunoCult Human CD3/CD28 T cell Activator | STEMCELL | 10971 |
| ImmunoCult-XF T cell Expansion Medium | STEMCELL | 10981 |
| Dynabeads Mouse T-Activator CD3/CD28 | Thermo Scientific | 11453D |
| Dynabeads M-280 Streptavidin | Thermo Scientific | 11205D |
| Ebioscience Flow Cytometry Staining Buffer | Invitrogen | 00-4222-57 |
| Cell-Tak Cell and Tissue Adhesive | Corning | 354240 |
| TetraSpeck Microspheres, 0.2 µm | Thermo Scientific | T7280 |

**Table S4. SLB reagents**

| **Reagent** | **Vendor** | **Catalog #** |
|---|---|---|
| 1-palmitoyl-2-oleoyl-sn-glycero-3-phosphocholine | Avanti Polar Lipids | 850457 |
| 1,2-dioleoyl-sn-glycero-3-[(N-(5-amino-1-carboxypentyl) iminodiacetic acid) succinyl] (nickel salt) | Avanti Polar Lipids | 790404 |
| 1,2-dioleoyl-sn-glycero-3-phosphoethanolamine-N-(cap biotinyl) (sodium salt) | Avanti Polar Lipids | 870273 |
| 1,2-dioleoyl-sn-glycero-3-phosphoethanolamine-N-[methoxy (polyethylene glycol)-5000] (ammonium salt) | Avanti Polar Lipids | 880230 |
| LiposoFast extruder | Avestin | LF-1 |
| Hellmanex | Sigma Aldrich | Z805939 |
| ICAM-1 | Sino Biological | 50440-M08H |
| $\text{H-2K}^{\text{b}}$–$\text{OVA}^{257–264}$ (SIINFEKL) | NIH Tetramer Core Facility | reagent ID 4143 |
| Nunc™ Lab-Tek™ II Chambered Coverglass | Thermo Scientific | 155382PK |
| Qdot 605 Streptavidin Conjugate | Thermo Scientific | Q10103MP |

### Captions for Movies S1 to S11

#### Movie S1. CD8 is constitutively enriched on effector T cell microvilli.

Representative three-dimensional post-expansion image of an OT-I effector T cell acquired by expansion microscopy (ExM). The movie begins with a rotation of the whole cell labeled for CD8 (red) and the membrane marker wheat germ agglutinin (WGA; light purple). It then zooms in on WGA-labeled microvilli containing CD8 (red) and CD62L (cyan). Imaris segmentations of microvilli (white) and of CD8 (red) and CD62L (cyan) clusters are overlaid to show cluster occupancy within individual microvilli.

#### Movie S2. CD8 moves with CD62L on microvilli during antigen surveillance.

Time-lapse lattice structured illumination microscopy (lattice SIM) of CD62L-labeled microvilli (cyan) and CD8 (red) during antigen surveillance. CD8 moves together with CD62L as microvilli extend and retract. White arrows mark microvilli that show this co-movement.

#### Movie S3. CD8 and TCR dynamically associate on microvilli during antigen surveillance.

Time-lapse lattice SIM of CD8 (red) and T cell receptor (TCR; green) during antigen surveillance, showing dynamic association between the two. White arrows mark CD8+ microvilli where TCR co-moves or transiently associates with CD8.

#### Movie S4. TIRF-SCM visualizes CD8 and TCR microclusters and microvillar footprints of an OT-I T cell with functional CD8 and TCR.

Total internal reflection fluorescence–based synaptic contact mapping (TIRF-SCM) of an OT-I T cell interacting with a supported lipid bilayer containing peptide–major histocompatibility complex (pMHC) and intercellular adhesion molecule 1 (ICAM-1). Top: CD8 (red) and TCR (green) microclusters. Bottom: corresponding microvillar footprints (FPs; dark regions on orange background).

#### Movie S5. TIRF-SCM visualizes CD8 and TCR microclusters and microvillar footprints of an OT-I T cell with functional TCR and blocked CD8.

TIRF-SCM of an OT-I T cell with CD8 blocked, interacting with a supported lipid bilayer containing pMHC and ICAM-1. Top: CD8 (red) and TCR (green) microclusters. Bottom: corresponding microvillar FPs (dark regions on orange background).

**Movie S6. TIRF-SCM visualizes CD8 and TCR microclusters and microvillar footprints of a C57BL/6 CD8+ T cell with functional CD8 and non-reactive TCR.**

TIRF-SCM of a C57BL/6 CD8+ T cell interacting with a supported lipid bilayer containing pMHC and ICAM-1. Top: CD8 (red) and TCR (green) microclusters. Bottom: corresponding microvillar FPs (dark regions on orange background).

**Movie S7. TIRF-SCM visualizes CD8 and TCR microclusters and microvillar footprints of an OT-I T cell with functional CD8 and TCR on a bilayer with 10% pMHC density.**

TIRF-SCM of an OT-I T cell interacting with a supported lipid bilayer containing 10% pMHC and ICAM-1. Top: CD8 (red) and TCR (green) microclusters. Bottom: corresponding microvillar FPs (dark regions on orange background).

**Movie S8. TIRF-SCM visualizes CD8 and TCR microclusters and microvillar footprints of an OT-I T cell with functional TCR and blocked CD8 on a bilayer with 10% pMHC density.**

TIRF-SCM of an OT-I T cell with CD8 blocked, interacting with a supported lipid bilayer containing 10% pMHC and ICAM-1. Top: CD8 (red) and TCR (green) microclusters. Bottom: corresponding microvillar FPs (dark regions on orange background).

**Movie S9. CD8 and TCR occupy microvillar footprints during early contact.**

Microvillar FPs (gray; binary mask from the microvillus contact analysis) make early contact with the bilayer and are then occupied by CD8 (red) and TCR (green) over time; CD8 and TCR are shown as binary masks from spot tracking. The white arrow marks an FP occupied by both CD8 and TCR.

**Movie S10. CD8 and TCR spot tracking captures interaction differences on the bilayer across conditions.**

CD8 (red) and TCR (green) spot tracking overlaid on CD8 and TCR fluorescence capturing differences in cell spreading and cSMAC formation across three conditions: OT-I T cell with functional CD8 and TCR ($CD8^{✓}TCR^{✓}$), OT-I T cell with functional TCR and blocked CD8 ($CD8^{✗}TCR^{✓}$), and C57BL/6 T cell with functional CD8 and non-reactive TCR ($CD8^{✓}TCR^{✗}$).

**Movie S11. Spot tracking captures CD8 and TCR pairing in live-cell TIRF-SCM.**

Spot tracking of CD8 (red) and TCR (green) in an OT-I T cell with functional CD8 and TCR interacting with a supported lipid bilayer. The movie begins with the whole cell, then zooms in on a CD8 spot and a TCR spot that pair for a period of time. FP intensity (dark regions on orange background) is measured inside these tracks over their full lifetime.
